# tidygensel and gensel: exact EHH-based selection scans with the positional Burrows-Wheeler transform

**DOI:** 10.64898/2026.12.15.774234

**Authors:** Jia-Xu Han, Andrea Manica

## Abstract

Statistics based on extended haplotype homozygosity (EHH), including iHS, nSL, XP-EHH, XP-nSL and iHH12, are widely used to detect recent positive selection. Existing implementations extend haplotypes outwards from each core locus, making their computational cost dependent on the extent of haplotype homozygosity, particularly around selective sweeps. Here, we introduce a new algorithm that computes EHH-based statistics exactly using the positional Burrows-Wheeler transform (PBWT), requiring only one sweep along each chromosome in each direction. By exploiting the relationship between adjacent haplotype matches in the PBWT and the match lengths of all haplotype pairs, we recover EHH curves in time linear in the number of haplotypes, largely independently of the distance over which homozygosity persists. The approach supports within-population and cross-population statistics, including analyses of unphased genotypes, while preserving the definitions and conventions of selscan. We implement the algorithm in a shared C++ library with two interfaces: tidygensel, an R package operating on tidypopgen file-backed genotype matrices, and gensel, a command-line tool operating directly on VCF files. Both implementations reproduce selscan v3.1.0 wherever EHH is defined, with only negligible numerical differences. Across benchmarks using whole human chromosomes and simulated data, gensel was 10–420 times faster than selscan when including input processing (median 27-fold). These improvements make EHH-based selection scans substantially more efficient, particularly for large genomic datasets and simulation-intensive analyses.

## 1 Introduction

Recent positive selection leaves long haplotypes at high frequency around the selected allele, because recombination has had little time to break down the haplotype on which the allele arose (Sabeti et al. 2002). Statistics based on extended haplotype homozygosity (EHH), the probability that two haplotypes are identical over an increasing distance from a core locus, quantify this signal. They include the integrated haplotype score iHS (Voight et al. 2006), the number of segregating sites by length nSL (Ferrer-Admetlla et al. 2014), their cross-population counterparts XP-EHH (Sabeti et al. 2007) and XP-nSL (Szpiech et al. 2021), and iHH12 (Torres et al. 2018), which pools the two most frequent haplotypes, as the H12 statistic of Garud et al. (2015), to capture soft sweeps. Versions for unphased data replace haplotypes by multilocus genotypes (Klassmann and Gautier 2022; Szpiech 2024). These statistics are popular because they are easy to compute and to interpret (Vitti et al. 2013; Rahman et al. 2026), and they are common inputs of machine-learning classifiers of sweeps, which require them to be computed on many simulated datasets (Rahman et al. 2025).

The established implementations, selscan (Szpiech and Hernandez 2014; Szpiech 2024; Rahman et al. 2025; Rahman et al. 2026), rehh (Gautier and Vitalis 2012; Gautier et al. 2017) and hapbin (Maclean et al. 2015), compute EHH by extending haplotypes outwards from each core locus, one locus at a time, refining the partition of the haplotypes into groups of identical sequences until EHH decays to a cutoff or a maximum distance is reached. The cost of a core is therefore proportional to the number of loci crossed by its extension, *T*, times a cost per locus that depends on the number of haplotypes *M*: at most *O*(*MT* ) for the dynamic programming algorithm of selscan 2.1 (Rahman et al. 2025), whose cost per locus is proportional to the number of haplotypes that carry the derived allele there. A scan of *L* loci thus costs up to 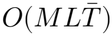, where 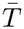 is the mean number of loci crossed by the extension of a core in each direction. 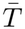 grows with marker density, with the extent of linkage disequilibrium and with the maximum extension (1 Mb by default), and it is largest around sweeps, where long haplotypes are the signal. Recent work made each step of the extension much cheaper, with bitsets and incremental updates (Maclean et al. 2015; Rahman et al. 2025), but every core still pays for its own extension, and neighbouring cores extend repeatedly over the same loci.

The positional Burrows–Wheeler transform (PBWT, Durbin 2014) removes this kind of repeated work from haplotype matching. Sweeping along a chromosome, it keeps the haplotypes sorted by their sequences read backwards from the current locus, together with a divergence array that records how far back each haplotype matches its predecessor in that order. Both are updated at each locus in time linear in the number of haplotypes, and together they give implicit access to all the matches between haplotypes that end at the current locus. The PBWT underlies fast phasing and imputation (Loh et al. 2016; Delaneau et al. 2019; Rubinacci et al. 2021) and the search for long matches and segments identical by descent (Naseri et al. 2019; Freyman et al. 2021; Sanaullah et al. 2021). It has also been used to find maximal perfect haplotype blocks (Alanko et al. 2020), a pattern proposed for selection scans (Cunha et al. 2018). The information it maintains is exactly what EHH needs: EHH at *t* loci from a core is the fraction of pairs of haplotypes whose match, starting at the core, extends over at least *t* loci.

Here we show how to compute EHH-based statistics exactly from the PBWT, and describe two programs that implement the method: tidygensel, a package for R (R Core Team 2026), and gensel, a standalone command-line program. Each chromosome is swept once in each direction. At each core, the PBWT gives the match lengths of adjacent haplotypes in its sorted order; the match length of any pair is the minimum over the adjacent pairs between them, and a monotone stack attributes all pairs to adjacent pairs in time linear in the number of haplotypes. The resulting EHH curve is an exact step function, which we integrate with selscan’s rules, at a cost per core that hardly depends on how far EHH extends. Since only the part of the curve before EHH decays is ever used, adjacent pairs that match beyond that point are discarded before the stack, using a cap on the decay carried over from the previous core. The same machinery gives the cross-population statistics from a single pooled PBWT, iHH12 by merging groups of identical haplotypes, and the unphased statistics from a three-allele PBWT. Both programs compile the same C++ code, which has no dependency on R, and give the same results. tidygensel works on genotypes stored in the file-backed matrices of tidypopgen (Carter et al. 2026), bringing selection scans into a tidy R workflow (Wickham et al. 2019). gensel reads VCF files directly, for pipelines outside R. Both reproduce the results of the latest version of selscan, v3.1.0, to its printed precision at every core where EHH is defined; they leave the other cores unscored.

## 2 Materials and Methods

### 2.1 EHH-based statistics

Consider a sample of *M* haplotypes and the *L* biallelic loci of a chromosome that are used to build haplotypes (all its loci, or those that pass a filter on allele frequency; Section 2.9), indexed 0, …, *L* − 1 in order of position; *x*_*h*_(*j*) ∈ {0, 1} is the allele of haplotype *h* at locus *j*, 1 being the derived (alternate) allele. Relative to a core locus, we call *offset t* ≥ 0 the locus *t* loci away in one direction (towards lower positions, “downstream”, or higher positions, “upstream”). Two haplotypes *match to offset t* if they carry the same alleles at the core and at offsets 1, …, *t*. For a set *S* of *m* haplotypes, let *P*_*S*_(*t*) be the number of unordered pairs in *S* that match to offset *t*. The EHH of *S* is

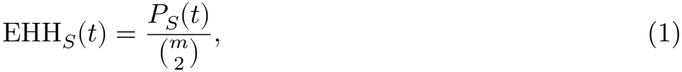

which equals the usual 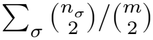, where *n*_*σ*_ is the number of copies of each distinct haplotype sequence *σ* spanning the core and the next *t* loci, since the matching pairs are the pairs of haplotypes with identical sequences (Sabeti et al. 2002; Rahman et al. 2026). A pair that matches to offset *t* also matches to all offsets 0, …, *t* − 1, so EHH never increases with *t*. (selscan’s alternative definition, 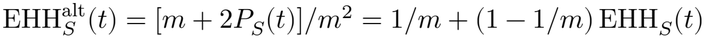, is the sum of squared haplotype frequencies, since 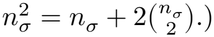 The observation on which the method rests is that EHH depends on the data only through *P*_*S*_(*t*), that is, through the distribution of the match lengths of pairs of haplotypes (the largest offset to which a pair matches, or −1 if it differs at the core). Eq. 1 is undefined for *m* < 2, since there is then no pair to compare; the alternative definition gives 1 for *m* = 1.

EHH, a step function of the offset, is integrated with the trapezoid rule over the offsets of each direction,

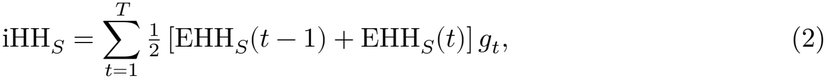

and the integrals of the two directions, each up to its own last offset, are added. The scaled distance between the loci at offsets *t* − 1 and *t* is *g*_*t*_ = *δ*_*t*_ min(1, *G*/Δ_*t*_), where Δ_*t*_ is their physical distance, *G* a gap scale (20 kb by default), and *δ*_*t*_ their genetic distance for iHS, XP-EHH and iHH12, or 1 for nSL and XP-nSL (Ferrer-Admetlla et al. 2014; Rahman et al. 2026). Thus, an interval longer than *G* counts as *G* base pairs at its own rate *δ*_*t*_/Δ_*t*_; *g*_*t*_ = *δ*_*t*_ if Δ_*t*_ = 0. The last offset *T* is set by selscan’s stopping rules (Section 2.2). Equivalently, iHH_*S*_ is the mean over the pairs of *S* of the scaled distance from the core to the last offset at which a pair matches, plus half the scaled length of the next interval if the pair stops matching within *T*.

Table 1 lists the statistics and the EHH curves each needs. iHS and nSL compare the haplotypes carrying each allele at the core, with unstandardised score log_10_(iHH_1_/iHH_0_), where iHH_*a*_ integrates the EHH of the haplotypes with allele *a* (the opposite sign to the ln(iHH_0_/iHH_1_) of Voight et al. (2006)); XP-EHH and XP-nSL compare all haplotypes of two populations, A and B, with score log_10_(iHH_*A*_/iHH_*B*_) (Sabeti et al. 2007; Szpiech et al. 2021). iHH12 integrates

**Table 1:**
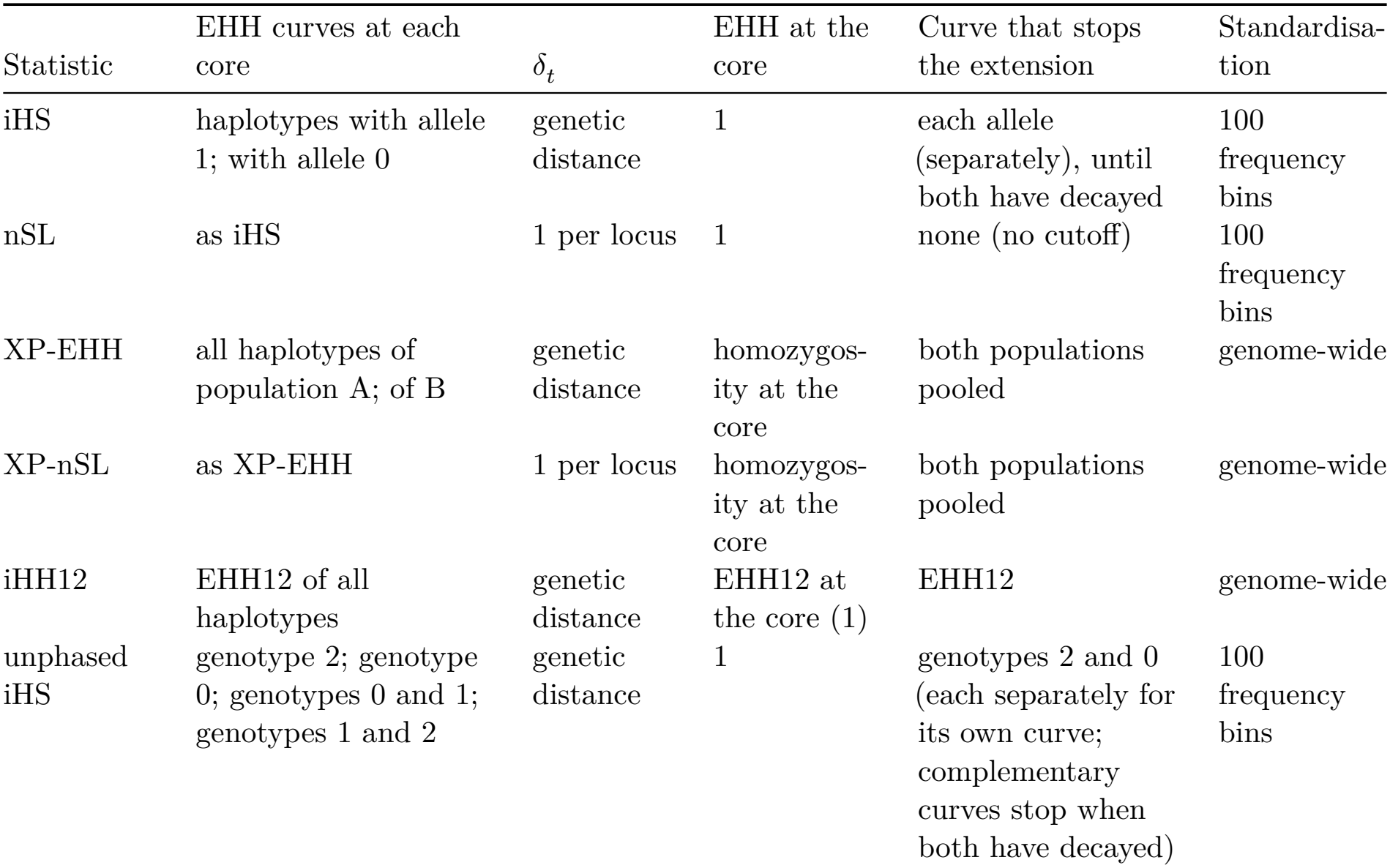
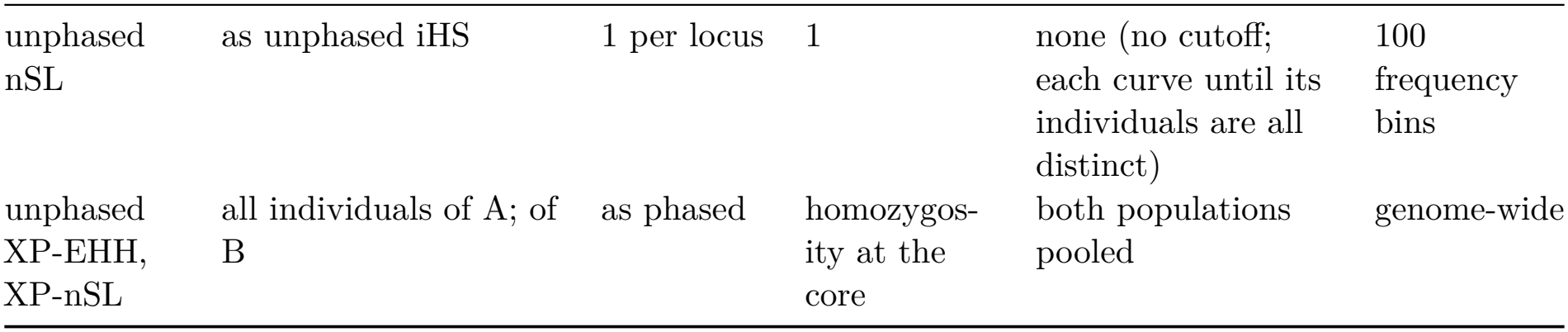
EHH-based statistics computed by tidygensel and gensel, following selscan (Szpiech and Hernandez 2014; Szpiech 2024; Rahman et al. 2026). The distance across an interval longer than the gap scale *G* is multiplied by *G*/Δ_*t*_. Physical distances can replace genetic ones (selscan’s `--pmap`).

| Statistic | EHH curves at each core | *δ<sub>t</sub>* | EHH at the core | Curve that stops the extension | Standardisa-tion |
|---|---|---|---|---|---|
| iHS | haplotypes with allele 1; with allele 0 | genetic distance | 1 | each allele (separately), until both have decayed | 100 frequency bins |
| nSL | as iHS | 1 per locus | 1 | none (no cutoff) | 100 frequency bins |
| XP-EHH | all haplotypes of population A; of B | genetic distance | homozygos-ity at the core | both populations pooled | genome-wide |
| XP-nSL | as XP-EHH | 1 per locus | homozygos-ity at the core | both populations pooled | genome-wide |
| iHH12 | EHH12 of all haplotypes | genetic distance | EHH12 at the core (1) | EHH12 | genome-wide |
| unphased iHS | genotype 2; genotype 0; genotypes 0 and 1; genotypes 1 and 2 | genetic distance | 1 | genotypes 2 and 0 (each separately for its own curve; complementary curves stop when both have decayed) | 100 frequency bins |
| unphased nSL | as unphased iHS | 1 per locus | 1 | none (no cutoff; each curve until its individuals are all distinct) | 100 frequency bins |
| unphased XP-EHH, XP-nSL | all individuals of A; of B | as phased | homozygos-ity at the core | both populations pooled | genome-wide |

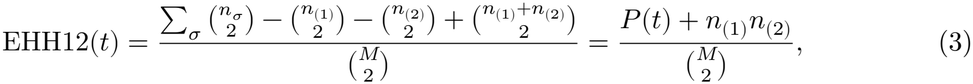

where *P* (*t*) is the number of pairs that match to offset *t* among all *M* haplotypes, and *n*_(1)_ ≥ *n*_(2)_ are the counts of the two most frequent distinct haplotypes at that offset (any two, if tied), with *n*_(2)_ = 0 if all *M* haplotypes are identical (Garud et al. 2015; Torres et al. 2018; Rahman et al. 2026). At the core (*t* = 0) there are at most two distinct haplotypes, the two alleles, so pooling the two most frequent ones gives EHH12(0) = 1. Like EHH, EHH12 never increases with *t*, although the product *n*_(1)_*n*_(2)_ can (Section 2.5).

For unphased data, each individual’s multilocus genotype (0, 1 or 2 copies of allele 1 at each locus) plays the role of a haplotype, and *M* and *m* count individuals (Szpiech 2024). For *a* ∈ {0, 2}, iHH_*a*_ integrates the EHH of the individuals with genotype *a* at the core, and ciHH_*a*_ that of the complementary individuals (genotypes 0 and 1 for *a* = 2; genotypes 1 and 2 for *a* = 0). Two individuals of a complementary set match to offset *t* ≥ 1 only if they have the same genotype at the core and at offsets 1, …, *t*; at the core itself, however, selscan sets the complementary EHH to 1, even when both complementary genotypes are present, which adds 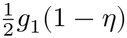 to ciHH_*a*_ in each direction, *η* being the fraction of the pairs of the complementary set that share the core genotype. With iHS_*a*_ = log_10_(iHH_*a*_/ciHH_*a*_), the score is iHS_2_ if iHS_2_ > iHS_0_ and −iHS_0_ otherwise (Rahman et al. 2026).

Scores are standardised by subtracting the mean and dividing by the sample standard deviation of the unstandardised scores of a set of loci: for iHS and nSL, the scored loci whose derived allele frequency falls in the same one of 100 bins of width 0.01 (the loci of bins with fewer than 20 scores, or whose scores are all equal, are not standardised); for XP-EHH, XP-nSL and iHH12, all the scored loci of the genome (Voight et al. 2006; Rahman et al. 2026).

### 2.2 Stopping rules

selscan extends the haplotypes from a core one locus at a time; if EHH at the core is already at or below the cutoff (0.05 by default), no step is taken and the integral is 0. Otherwise, after each step it adds the trapezoid of each curve still being integrated, then stops if the EHH of the stopping curve is at or below the cutoff or if the extension has reached a maximum distance (1 Mb, or 100 loci for nSL and XP-nSL). For phased iHS, the curve of each allele stops being integrated once its own EHH has reached the cutoff (that step included), and the extension goes on until the EHH of both alleles has reached the cutoff. For unphased iHS, the curve of each homozygous class stops at its own decay, and the two complementary curves are integrated until both homozygous classes have decayed. XP statistics integrate both populations until the EHH of the pooled sample reaches the cutoff, and iHH12 until EHH12 itself does (EHH12 never falls below 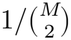, since the two pooled haplotypes always form a pair). nSL (phased and unphased) has no cutoff: the integration of each curve, including the complementary curves of unphased nSL, stops when all its haplotypes are distinct, and the extension when all the haplotypes of the sample are, or at the maximum extension. With the alternative definition, EHH never falls below 1/*m* > 0, so iHS and nSL (not the XP statistics or iHH12) also stop the extension as soon as all the haplotypes of the sample (for unphased data, all the individuals) are distinct, as selscan v3.1.0 does; a curve that has not decayed is integrated to the end of the extension. Unphased iHS and nSL cores where the frequency of heterozygotes exceeds one minus the minimum minor allele frequency are not scored. Nor is a core whose extension, in either direction, would cross an interval between loci longer than a maximum gap (200 kb by default), or would run past the end of the chromosome (unless truncation is allowed, in which case it is integrated up to the end). The integrals of the two directions are then added, and the statistics that are logarithms of ratios require all these sums to be strictly positive: otherwise the core is left unscored, with a status that reports a null integral. Some of these rules differ between selscan versions (Section 3.1); tidygensel and gensel follow the latest, v3.1.0, which agrees with the published definitions (Rahman et al. 2026).

We add one rule to selscan’s: a core is not scored if a set of haplotypes whose EHH the statistic needs has fewer than two members, since its EHH is then undefined (Eq. 1). This applies to phased iHS and nSL cores where fewer than two haplotypes carry the derived allele, or the ancestral allele. It applies to unphased iHS and nSL cores with fewer than two individuals homozygous for the derived allele, or for the ancestral allele, since the unphased score needs both homozygous classes (Rahman et al. 2026, Eq. 9); the complementary sets then have at least two members too. It also applies to all the cores of an XP scan in which a population has fewer than two haplotypes. With the alternative definition of EHH, a single member suffices. selscan scores most such cores (Section 3.1), because it sets EHH to 1 at the core and to 0 beyond, so that a class with a single haplotype gets half the first interval as its integral. The rule matters little for phased data at the default threshold of 0.05 on the minor allele frequency, where a singleton can be a core only in samples of at most 20 haplotypes. It matters much more for unphased data from small samples: at Hardy–Weinberg proportions, a locus with a minor allele frequency of 0.1 has on average only 0.01 *n* individuals homozygous for the minor allele in a sample of *n* individuals (Section 3.1).

Rather than extending haplotypes independently from each core locus, our approach processes the chromosome sequentially using the PBWT. At each locus, the PBWT provides a compact representation of the matching lengths between haplotypes. The following sections show how this information can be used to compute EHH without explicitly comparing all haplotype pairs or extending each core separately.

### 2.3 The positional Burrows–Wheeler transform

In a forward sweep, the loci of a chromosome are added in order of position; step *k* ∈ {0, …, *L*−1} adds locus *k*. After step *k*, the PBWT holds the order *a*_*k*_, a permutation of the haplotypes sorted lexicographically by their sequences read backwards from step *k*, (*x*_*h*_(*k*), *x*_*h*_(*k* − 1), …, *x*_*h*_(0)), and the divergence array *d*_*k*_, where *d*_*k*_[*i*] ∈ {0, …, *k* + 1} is the first step from which *a*_*k*_[*i* − 1] and *a*_*k*_[*i*] are identical up to step *k* (*d*_*k*_[*i*] = *k* + 1 if they differ at step *k*) (Durbin 2014). Adding step *k* + 1 is a stable partition of *a*_*k*_ by the allele at that step, during which running maxima of the divergences give *d*_*k*+1_ (two haplotypes that become adjacent have matched since the largest divergence between them in *a*_*k*_) (algorithm 2 of Durbin 2014): *O*(*M*) operations per locus, with one bucket per allele. A backward sweep is the same process with the loci in reverse order. If a core locus is added at step *q*, a forward sweep sorts the haplotypes by their sequences read from the core towards lower positions, which is the downstream extension (offset *t* is step *q* − *t*), and a backward sweep gives the upstream extension (Fig. 1 A). The sweeps never extend from a core: they visit each locus once per direction.

**Figure 1:**
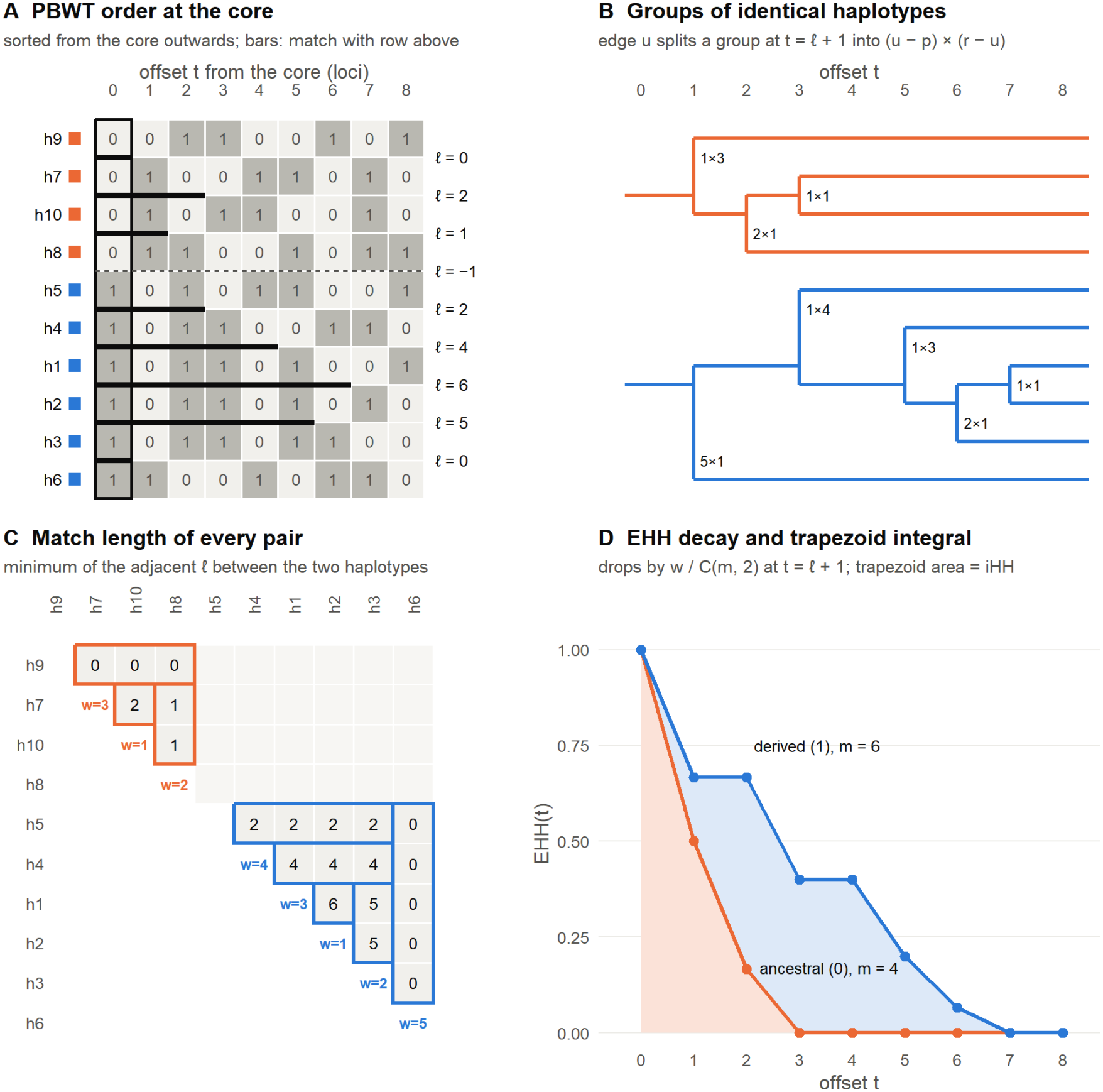
How the kernel of tidygensel and gensel obtains EHH curves from the PBWT, on a toy example of 10 haplotypes; every quantity shown is computed by the code that draws the figure, which checks it against brute force. (A) Haplotypes in PBWT order after a sweep reaches the core (offset 0), shown as read from the core outwards (for a forward sweep, towards lower positions). Haplotypes carrying each core allele form a block (coloured squares: blue, derived; orange, ancestral). The bar between two adjacent haplotypes spans the loci over which they match, and *l* is their adjacent match length, in loci beyond the core (−1: different alleles at the core). (B) Groups of identical haplotypes along the offset: edge *u* splits a group of identical haplotypes into *u* − *p*_*u*_ and *r*_*u*_ − *u* haplotypes at offset *l*_*u*_ + 1, so that *w*_*u*_ = (*u* − *p*_*u*_)(*r*_*u*_ − *u*) pairs stop matching there. (C) The match length of every pair is the minimum of the adjacent *l* between them (pairs across blocks, blank, differ at the core). Each pair is attributed to its rightmost minimal edge; the pairs attributed to edge *u* form the rectangle [*p*_*u*_, *u* − 1] × [*u, r*_*u*_ − 1], whose size *w*_*u*_ is shown on the diagonal below its corner cell. (D) EHH decay of each core allele, dropping by 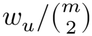 at offset *l*_*u*_ + 1; consecutive integer offsets are joined linearly so that the shaded areas equal the trapezoid integrals (iHH, here with unit distances).

At a core added at step *q*, let

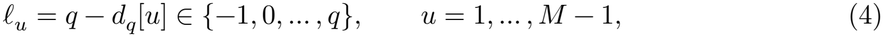

be the *adjacent match length* of the haplotypes at positions *u* − 1 and *u* of *a*_*q*_ (we call the pair of positions (*u* − 1, *u*) *edge u*): the number of loci beyond the core over which they match, or −1 if they carry different alleles at the core. They are identical at steps *d*_*q*_[*u*], …, *q*, that is, at offsets 0, …, *q* − *d*_*q*_[*u*], and *l*_*u*_ = *q* if they match up to the first locus of the sweep. Two properties make the PBWT the right structure for EHH:

1. **Blocks**. Haplotypes that carry the same allele at the core are contiguous in *a*_*q*_, because the core allele is the first symbol of the sort key; blocks are separated by edges with *l*_*u*_ = −1.
2. **Minima**. For positions *i* < *j*, haplotypes *a*_*q*_[*i*] and *a*_*q*_[*j*] match to offset *t* if and only if min_*i*<*u*≤*j*_ *l*_*u*_ ≥ *t*. This is the classical property of sorted strings, whose longest common prefix is the shortest of the common prefixes of the consecutive strings between them (Kasai et al. 2001): if two haplotypes share their first *t* + 1 symbols, so do all the haplotypes sorted between them; conversely, if every adjacent pair between them shares these symbols, so do the two haplotypes.

The *M* − 1 adjacent match lengths (Eq. 4) thus encode the match lengths of all 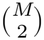 pairs (Fig. 1 C).

### 2.4 From adjacent match lengths to EHH curves

Although the PBWT stores match lengths only between adjacent haplotypes, these are sufficient to determine the match lengths of all haplotype pairs. Since EHH depends only on the distribution of these match lengths, we need to count how many pairs have each match length, rather than enumerate the pairs themselves. We show below how to obtain these counts in linear time using a monotone stack.

#### Attribution of pairs to edges

Consider a block of *m* haplotypes at positions 0, …, *m* − 1 of the order, with adjacent match lengths *l*_1_, …, *l*_*m*−1_. We attribute each pair (*i, j*), *i* < *j*, to the rightmost edge *u* ∈ (*i, j*] with the smallest *l*_*u*_; by the minima property, *l*_*u*_ is the match length of the pair. For each edge *u*, let *p*_*u*_ be the nearest edge to its left with a strictly smaller length (*p*_*u*_ = 0 if there is none), and *r*_*u*_ the nearest edge to its right with a smaller or equal length (*r*_*u*_ = *m* if there is none). A pair (*i, j*) is attributed to *u* if and only if *p*_*u*_ ≤ *i* < *u* ≤ *j* < *r*_*u*_: no edge between *i* and *u* is shorter than *l*_*u*_, and no edge between *u* and *j* is as short. The pairs attributed to *u* thus form a rectangle in the matrix of pairs (Fig. 1 C), of size

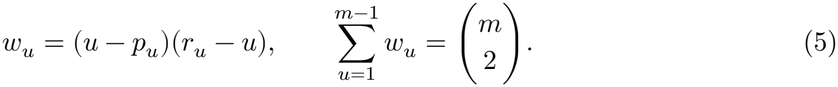

The sum holds because every pair is attributed to exactly one edge. All the *p*_*u*_ and *r*_*u*_ (the “all nearest smaller values” of the sequence *l*; Berkman et al. (1993)) are found in a single pass over the edges, keeping a stack of edges of strictly increasing length: when edge *v* pops edge *u* from the stack (because *l*_*v*_ ≤ *l*_*u*_), *r*_*u*_ = *v*, and *p*_*u*_ is the edge below *u* in the stack; edges never popped have *r*_*u*_ = *m*. Each edge is pushed and popped once, so the pass costs *O*(*m*). The stack reads the divergence array directly: it compares the offsets *l*_*u*_ + 1 = *q* + 1 − *d*_*q*_[*u*], which is the same as comparing match lengths, so that no array of match lengths is written at a core. This is the bottom-up traversal of the lcp-interval tree of an enhanced suffix array (Abouelhoda et al. 2004): for phased haplotypes and *l*_*u*_ < *q*, the positions *p*_*u*_, …, *r*_*u*_ − 1 hold a maximal group of haplotypes that match to offset *l*_*u*_, which edge *u* splits at offset *l*_*u*_ + 1 into groups of *u* − *p*_*u*_ and *r*_*u*_ − *u* haplotypes (Fig. 1 B). With the three genotypes of unphased data (Section 2.7), a group can split three ways at one offset, through two edges of equal length; their two rectangles together hold exactly the pairs that stop matching there, so that Eq. 5 and Eq. 6 remain exact.

#### EHH as a step function

The *w*_*u*_ pairs attributed to edge *u* match to offset *l*_*u*_ and no further, so

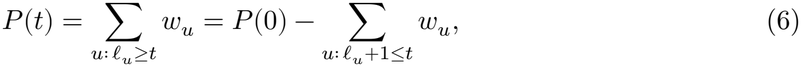

a non-increasing step function of the offset with at most *m* − 1 steps, at offsets *l*_*u*_ + 1 (Fig. 1 D). For each edge, the kernel records an event (*l*_*u*_ + 1, *w*_*u*_). With the stack, events are accumulated without sorting: their weights are summed as 64-bit integers in a dense array indexed by offset, and the offsets used are marked in a bitset, which is then read in increasing order of offset with count-trailing-zeros instructions, in *O*(*m* + *E*/64) operations, where *E* is the largest offset with an event. All pair counts are integers, which double-precision numbers represent exactly up to 2^53^ (enough for the pairs of more than 10^8^ haplotypes), so the curve is exact.

#### Edges beyond a cap

The step function (Eq. 6) up to an offset *c*, which we call a *cap*, needs only the edges whose step is at or below it (*l*_*u*_ + 1 ≤ *c*). An edge with *l*_*u*_ + 1 > *c* produces no step at or below *c*. It is also never a bound *p*_*v*_ or *r*_*v*_ of an edge *v* with *l*_*v*_ + 1 ≤ *c*, because the bounds of an edge are never longer than the edge itself. Dropping it, while the edges that are kept retain their positions in the order, therefore leaves *p*_*v*_ and *r*_*v*_, and so *w*_*v*_ (Eq. 5), unchanged for every edge *v* with *l*_*v*_ + 1 ≤ *c*. A first, branch-free pass over the block keeps the edges with *l*_*u*_ + 1 ≤ *c*, with their positions, and only these are used to build the curve. The cap is at most *T*_max_, the largest offset that can be reached from the core, set by the end of the chromosome (*q*) and by the maximum extension. It is usually much smaller, close to the offset where EHH decays (Section 2.5).

#### Integration with the stopping rules

From the steps of the curves, we compute directly the quantities that selscan obtains by stepping through the loci:

- *Distances*. Along each sweep, the cumulative scaled distances 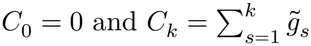 (where 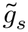 is the scaled distance between steps *s* − 1 and *s*) are computed once, so that the scaled distance from a core at step *q* to offset *t* ∈ {0, …, *q*} is *D*(*t*) = *C*_*q*_ − *C*_*q*−*t*_, in *O*(1).
- *Cutoff*. EHH is non-increasing and changes only at the steps, so the first offset at which it is at or below the cutoff is 0 if EHH(0) is already at or below the cutoff, or the offset of a step, found by scanning the steps.
- *Maximum extension*. The first offset at or beyond the maximum distance is found by binary search in the cumulative physical distances (for nSL and XP-nSL, it is the maximum number of loci).
- *Gaps and chromosome ends*. For every step of the sweep, we store the last preceding interval longer than the maximum gap, which tells in *O*(1) whether the extension from a core would cross such an interval before stopping. A sweep that has reached a core at step *q* holds offsets 0, …, *q* only, so an extension that would run past the end of the chromosome is recognised by a stopping offset larger than *q*.
- *Integral*. Over a run of offsets *t*_1_ ≤ *t* ≤ *t*_2_ in which EHH is constant and equal to *H*, the trapezoids of Eq. 2 for *t*_1_ < *t* ≤ *t*_2_ sum to *H* [*D*(*t*_2_) − *D*(*t*_1_)]; at a step *t*, the trapezoid is 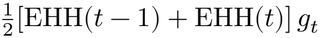. iHH is therefore a sum over the steps of the curve, computed in *O*(*m*) operations whatever the number of loci it spans.

These operations take the same decisions as selscan’s loop (stop, skip or truncate) and give the same sums of trapezoids, up to floating-point rounding (relative differences of the order of 10^−15^). EHH is computed as a single ratio of two exact integers, so that ties between EHH and the cutoff are resolved as in exact arithmetic.

Together, the PBWT and monotone stack recover the distribution of pairwise match lengths at each core in time linear in the number of haplotypes. This distribution determines the complete EHH curve, without explicitly extending haplotypes from the core. The operations above integrate it with the stopping and distance conventions of selscan. Since only the part of a curve before EHH decays is used, the next section shows how the other edges are discarded before the stack.

### 2.5 Only the edges before EHH decays

Only the part of a curve up to the first offset where EHH reaches the cutoff is ever used: the decay is found by reading the steps in increasing order of offset, and the integrals stop there or earlier. Most edges lie beyond this point. In a synthetic dataset of two populations of 1,000 haplotypes and 100,000 loci, built as mosaics of the haplotypes of selscan’s example data in a copying model (Li and Stephens 2003), they made up 51% of the edges for iHS and 88% for XP-EHH, whose pooled EHH decays fast. The curves of a core are therefore first built with only the edges at or below a cap *c* (Section 2.4) derived from the decay at the previous core of the same sweep. If EHH decays at or before *c*, the curve up to the decay is the same as with all the edges, and so is every result. If it does not, the curves are built again with a cap of min(4*c* + 64, *T*_max_), and so on until EHH decays or the cap reaches *T*_max_, which is the computation without any cap. The cap changes the work done, never the results: these do not depend on the previous core, nor on where the parallel chunks of a sweep start (Section 2.9).

For curves of all the haplotypes in the sample (the pooled EHH that stops XP statistics, and the EHH12 that stops iHH12), the cap is a bound and a single attempt always suffices. These curves cover the same haplotypes, and so the same number of pairs, at every core. Take a core at step *q*′ and a later core at step *q* > *q*′ of the same sweep. A pair that matches to offset *t* ≥ *q* − *q*′ from *q* is identical at steps *q* − *t*, …, *q*, so it is also identical at steps *q* − *t*, …, *q*′, and matches to offset *t* − (*q* − *q*′) from *q*′. Hence 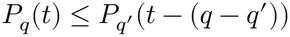. If EHH from *q*′ first reaches the cutoff at offset *T* ′, EHH from *q* reaches it at offset *T* ′ +(*q* −*q*′) or earlier, and *c* = min(*T* ′ +(*q* −*q*′), *T*_max_) is never too small (at the first core of a sweep, and after a core whose EHH did not reach the cutoff within its own *T*_max_, *c* = *T*_max_). The same holds for EHH12 (Eq. 3), because the groups of identical haplotypes at offset *t* from *q* refine those at offset *t* − (*q* − *q*′) from *q*′, and refining the groups never increases EHH12. The numerator of Eq. 3 is the number of pairs within the groups once the two largest are merged, and merging groups never decreases the pairs within groups. If the two largest groups at (*q, t*) lie in the same group at (*q*′, *t* − (*q* − *q*′)), the merged grouping still refines the coarser one, and has at most its 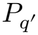 pairs; if they lie in two different coarser groups *A* and *B*, it refines the coarser grouping with *A* and *B* merged, and has at most 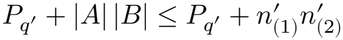 pairs. In both cases EHH12 at *q* is at most EHH12 at *q*′.

For the curve of each allele of a single population, which covers different haplotypes at each core, the cap is only a guess, *c* = min(*T* ′ + ⌊*T* ′/4⌋ + 8, *T*_max_), where *T* ′ is the decay of the same allele at the previous core. On the synthetic dataset, 18% of the iHS cores needed a second attempt; tighter margins were slower, and wider ones kept more edges. nSL has no cutoff, and its EHH rarely reaches zero within its maximum extension of 100 loci, so it gains only from discarding the edges beyond *T*_max_.

The same PBWT representation and pair-counting approach can be used for all the EHH-based statistics considered here. What differs between statistics is which haplotype pairs contribute to each curve and how those curves are combined. We describe these adaptations below.

### 2.6 Cross-population statistics

XP-EHH and XP-nSL need the EHH of all the haplotypes of each population, and the EHH of the two populations pooled, which decides when the extension stops. We run a single PBWT over the pooled haplotypes of the two populations. The minima property holds for any subset of the sorted order: the match length of two haplotypes of population A is the minimum of the pooled adjacent lengths between them, and the pooled stack attributes the pair to an edge of exactly that length. With *N*_*A*_[*i*] the number of haplotypes of population A among the first *i* positions of the pooled order (*N*_*A*_[0] = 0), the pairs of population A attributed to edge *u* are those of the rectangle [*p*_*u*_, *u* − 1] × [*u, r*_*u*_ − 1] (Eq. 5) whose two haplotypes both belong to A:

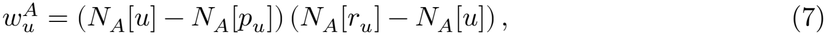

and similarly for population B (using *N*_*B*_[*i*] = *i* −*N*_*A*_[*i*]). A first, branch-free pass over the pooled order keeps the edges at or below the cap (Section 2.5), each with its position, its offset and its prefix count *N*_*A*_[*u*]. It also keeps the edges between the blocks of the core alleles (or genotypes, for unphased data; *l*_*u*_ = −1), which produce no step but bound the others. The stack carries the prefix counts in its entries, so a single stack pass gives the three step functions (pooled, A and B, via Eq. 5, Eq. 7 and Eq. 6). Their events share one bitset, and the three weights of an offset are stored side by side. The number of pairs of each curve at the core, *P* (0), is the sum of the pairs within each allele block, from the block sizes and the prefix counts at the block boundaries. As in selscan, the EHH of each curve at the core is the homozygosity at the core itself (the fraction of pairs that share the core allele), and there is no filter on allele frequency: the loci that segregate in the pooled sample build the haplotypes and are the cores. Loci that do not segregate split no haplotypes, but they would count in the distance of XP-nSL and change the gap scaling, so they are not used, as in selscan v3.1.0.

### 2.7 Unphased statistics

For unphased data, each individual is one sequence over the alphabet {0, 1, 2}, and the PBWT is the same with three buckets (one running maximum of the divergences per bucket). At a core, the individuals with genotypes 0, 1 and 2 form three blocks, each processed by its own stack pass. The curves of the complementary sets (genotypes 0 and 1, for ciHH_2_; 1 and 2, for ciHH_0_) are obtained by merging the steps of two blocks, since pairs from different blocks never match, and normalising by the number of pairs in the union (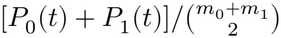at *t* ≥ 1, for ciHH_2_). As in selscan, EHH at the core is set to 1 for the four curves, and cores where the frequency of heterozygotes exceeds one minus the minimum minor allele frequency are not scored. This check, and the check for too few homozygous individuals (Section 2.2), use only the sizes of the three blocks, so they are made before any curve is built. The curves of the two homozygous classes start from one cap, the larger of their two guesses, and each is rebuilt with larger caps until its own EHH decays (Section 2.5). Since the merged curves are integrated up to the later of the two decays (for nSL, up to the offset where the heterozygous individuals are also all distinct), every block ends up with the edges up to that offset. Unphased XP statistics use a pooled three-allele PBWT with population prefix counts (Section 2.6); their cores are the loci with more than one genotype in the pooled sample, so that a locus where every individual is heterozygous is not a core.

### 2.8 iHH12

EHH12 (Eq. 3) needs, at each offset, the number of matching pairs *P* (*t*) and the sizes *n*_(1)_ ≥ *n*_(2)_ of the two largest groups of identical haplotypes. By the minima property, the groups at offset *t* are the maximal runs of the order joined by edges with *l*_*u*_ ≥ *t* (Fig. 1 B). We build them from the largest offset needed down to the core. The groups at the cap *c* (Section 2.5) are set up directly as the maximal runs of consecutive edges with *l*_*u*_ ≥ *c*. The same pass collects the edges with 0 ≤ *l*_*u*_ < *c*, which are then added in decreasing order of length (a counting sort of the lengths, or a comparison sort when *c* > 8*M* + 64). Joining two adjacent runs is *O*(1), using arrays that map the first and last positions of each run to its other end, and adds *a b* matching pairs for runs of *a* and *b* haplotypes. The number of groups of each size and a bitset of the sizes present give *n*_(1)_ and *n*_(2)_ after each batch of edges of equal length: since joining only creates larger groups, the largest size *n*_(1)_ never decreases and is read in *O*(1), while *n*_(2)_ equals *n*_(1)_ if at least two groups share that size and otherwise is found by scanning the bitset downwards from *n*_(1)_ − 1. This gives EHH12 as an exact step function up to the cap. The extension stops at the first offset where EHH12 is at or below the cutoff (Torres et al. 2018), which the cap bounds (Section 2.5), so a single pass per core suffices; the curve is then integrated as above.

### 2.9 Implementation

Having described how EHH statistics are recovered from the PBWT, we now turn to their implementation in tidygensel and gensel. We first describe the handling of genotype data and computational parallelisation, then explain how we validated the results against selscan and assessed computational performance.

#### Shared code

The method is implemented in C++17 and depends only on the standard library and, optionally, on OpenMP (S1 in Supplementary Material). The code has two parts. The kernel holds everything described above, namely the PBWT sweeps, the EHH curves, the integrals with selscan’s rules, and the parallelism. The results layer holds what is decided around the kernel. It sets the kernel parameters fixed by each statistic, chooses the loci used to build haplotypes and the core loci from the allele counts of each population, gives each locus its status, and computes the scores and their standardisation. By default the loci used to build haplotypes have a minor allele frequency of at least 0.05, as in selscan, and all of them are cores. XP statistics use all the loci that segregate in the pooled sample. The kernel reads a matrix with one byte per diploid genotype, stored by locus, and works on a list of tasks, one per population (or pair of populations) and chromosome. While it decodes a locus, the kernel counts the haplotypes that carry each allele, and a missing genotype at a locus that is used stops the scan with an error. These counts suffice to check that a core does not have too many heterozygotes and has enough haplotypes in each class (Section 2.2), so these checks are made before any curve is built. The kernel returns the integrals and a status for each core and direction.

#### Front ends

Both front ends, tidygensel and gensel, compile the kernel and the results layer unchanged, and each adds only its own input, options and output (Table 2). tidygensel works on `gen_tibble` objects of the R package tidypopgen (Carter et al. 2026), which store phased or unphased genotypes in a memory-mapped, file-backed matrix of bigstatsr (Privé et al. 2018). The functions `loci_ihs()`, `loci_nsl()`, `loci_xpehh()`, `loci_xpnsl()` and `loci_ihh12()` take a `gen_tibble` grouped by population. They pass the kernel the address of the memory-mapped file through Rcpp (Eddelbuettel and François 2011), so that the genotype matrix is never copied into memory. They return a tibble with one row per locus (and population), aligned with the loci table. It holds the integrals, the unstandardised and standardised scores, and a status that explains why a locus has no score. Other functions standardise scores, find windows enriched in extreme scores and compute the decay of EHH around a focal locus. gensel is a command-line program that reads VCF files directly, one chromosome at a time (Manica 2026). It keeps in memory the genotypes of the biallelic SNPs used by at least one population, in the same one-byte encoding as tidygensel. It standardises the scores across all the chromosomes of a run and writes them as tab-separated files with the same columns as the tidygensel functions, together with a log.

**Table 2:**
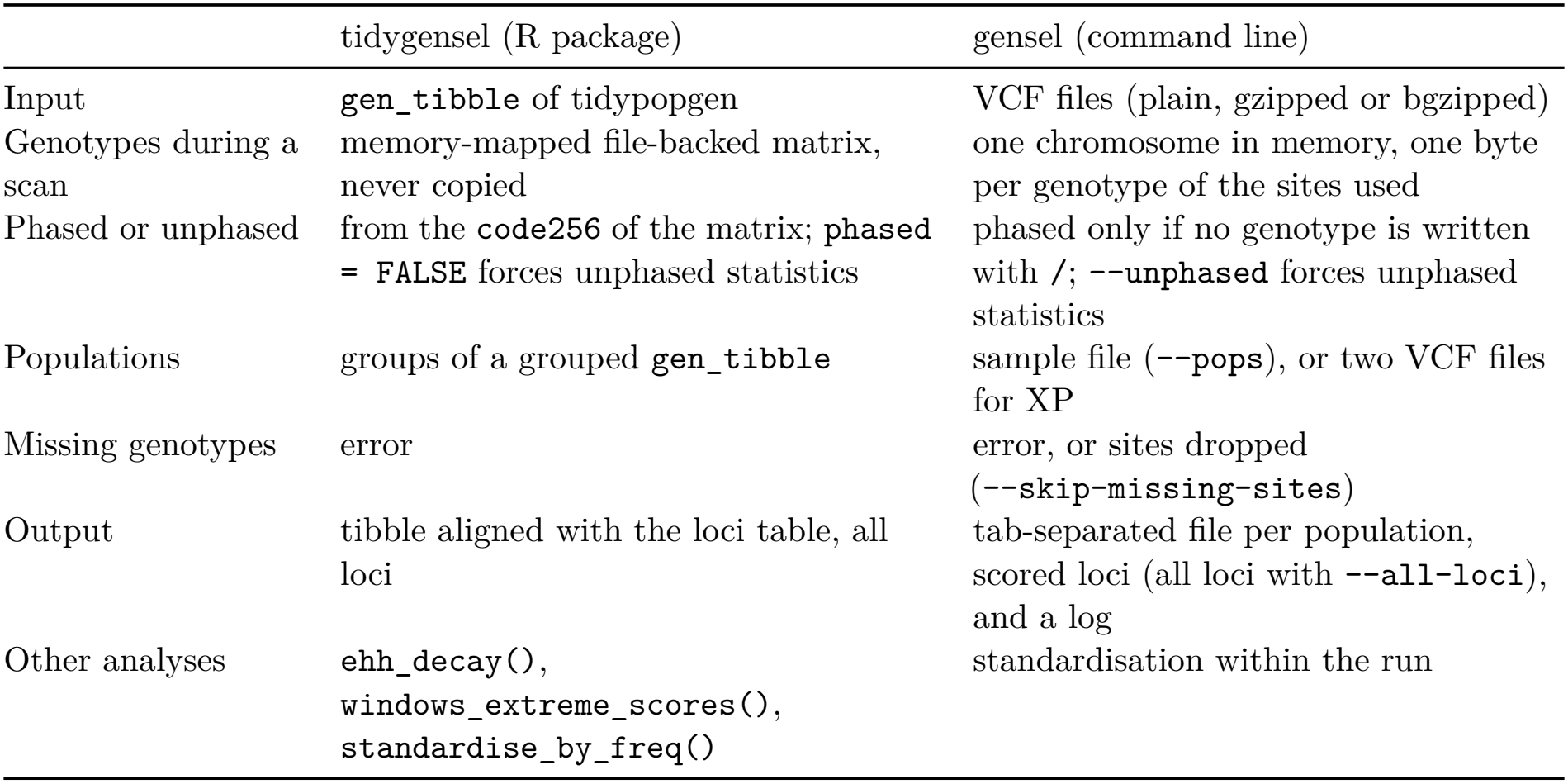
The two front ends of the shared C++ code. Both compute iHS, nSL, iHH12, XP-EHH and XP-nSL, phased and unphased (iHH12 phased only), with the same parameters, defaults, loci, scores, statuses and standardisation.

#### Parallelism

Each task has two independent sweeps, one per direction, which run as OpenMP tasks (Dagum and Menon 1998). When there are fewer than two sweeps per thread, for instance for one population on one chromosome, each sweep is also split into chunks of at least 2,000 consecutive loci, which compute their cores in parallel. No core extends beyond the maximum extension, so a chunk does not need the order of the haplotypes over the whole sweep before it. Each chunk therefore starts its own PBWT, with all its divergences equal, at the locus where the maximum extension of its first core is reached, and advances it to that core with updates only (its warm-up). The order that the chunk reaches differs from that of a single pass only in matches that start before the warm-up, which no core of the chunk uses. When the maximum extension does not bound the warm-ups, for instance when it is unlimited, the thread that owns a sweep instead advances a single PBWT. This thread launches each chunk from a copy of that PBWT, in its exact starting state. Results are therefore identical for any number of threads or chunks.

### 2.10 Complexity

The computational advantage of the PBWT approach comes from replacing repeated extensions from individual cores with chromosome-wide sweeps and linear-time processing of adjacent matches. A sweep costs *O*(*M*) per locus to decode the genotypes and update the PBWT (S2 in Supplementary Material). The update is skipped at monomorphic loci. With at least 32,768 phased haplotypes, it reads alleles packed into one bit each. At a core, finding the offset of the maximum extension costs *O*(log *L*), and selecting the edges at or below the cap *c* costs *O*(*M*). Building and reading a curve from the *K* ≤ *M* − 1 edges kept then costs *O*(*K* + *c*/64), where *c*/64 is the scan of a bitset. A scan of *L* loci therefore costs 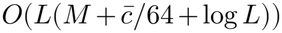 per direction, where 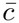 is the mean cap over cores, when one attempt per curve suffices. One attempt always suffices for XP statistics, whose cap is a bound (Section 2.5). The cap of the iHS curves is a guess, and a failed attempt repeats the *O*(*M*) selection pass with a larger cap. In our benchmark, 17 to 58% of the cores and directions of iHS needed more than one attempt, so the cost keeps the same order in practice. iHH12 costs *O*(*M* + *c*) per core with a counting sort when *c* ≤ 8*M* + 64, and *O*(*M* log *M*) otherwise. Extension-based methods cost up to 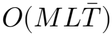 (Rahman et al. 2025). The gain can therefore reach the order of 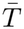, which ranged in our benchmark from 56 loci, for unphased XP-nSL, to more than 5,000 loci, for phased iHS on the simulated sweep (Section 3.2). Memory per sweep is linear in the numbers of haplotypes and loci. Each chunk that runs at once has its own PBWT (16 bytes per haplotype), and a sweep holds the cumulative distances and the gap positions of its loci (20 bytes per locus). The genotypes stay in the memory-mapped file in tidygensel, whereas gensel holds those of one chromosome in memory, one byte per genotype.

### 2.11 Validation

We validated the two programs in four ways (S3 in Supplementary Material). First, the tests of tidygensel include an independent and deliberately simple R implementation of selscan’s rules, which extends haplotypes from each core one locus at a time. tidygensel agrees with this implementation to a relative tolerance of 10^−10^ for all statistics, phased and unphased, over a grid of parameter values on simulated data, and on random small datasets chosen to exercise edge cases. Second, we compared tidygensel with the binaries of selscan v2.0.0, v3.0.1 and v3.1.0 (Szpiech et al. 2026) on the example data distributed with selscan, with default parameters. These data are a single population of 50 haplotypes and 8,324 loci, and two populations of 124 haplotypes each and 12,920 loci. Consecutive haplotypes were paired into diploid genotypes for the unphased statistics. We also compared tidygensel with v3.1.0 on variants of these data that exercise rules which the defaults do not, such as long gaps, the alternative definition of EHH and the inclusion of low-frequency loci. Third, the tests check that the results do not depend on the number of threads or of chunks per sweep. Fourth, the tests of gensel compare its outputs with those of tidygensel at every locus, for every statistic, phased and unphased.

### 2.12 Benchmarks

The benchmark replicated the design of Rahman et al. (2025) and compared tidygensel and gensel with selscan v3.1.0, the version whose rules they follow (Section 3.1). The real data were chromosomes 19, 10, 6 and 1 of the 1000 Genomes Project (1000 Genomes Project Consortium et al. 2015; Lowy-Gallego et al. 2019; Byrska-Bishop et al. 2022), with 3,202 individuals for chromosomes 19 and 6 and 2,503 for chromosomes 10 and 1. The analyses were phased iHS on each chromosome, with all individuals pooled into one large sample as in Rahman et al. (2025), and XP-EHH and XP-nSL between CEU and CHB on chromosome 1, without filtering on allele frequency. The benchmark also included a neutral simulation (10,000 haplotypes) and a sweep simulation (20,000 haplotypes) made with msprime (Kelleher et al. 2016; Baumdicker et al. 2022), and the scaling of run time and memory with sample size (10,000 to 500,000 haplotypes). The other statistics, and the unphased statistics, were run on the same data. Two other implementations, rehh (Gautier et al. 2017) and hapbin (Maclean et al. 2015), are one to several orders of magnitude slower than selscan. We therefore timed all five programs on two windows of the real data only, namely 5 Mb of chromosome 19 with all 3,202 individuals, and 50 Mb of chromosome 1 for CEU against CHB. Finally, we timed two analyses of a whole sample as users run them, from the VCF file of chromosome 19 with 8 threads. These analyses were iHS and nSL in each of the 26 populations of the 1000 Genomes Project, and XP-EHH between every pair of its five continental groups. The selscan workflow includes writing one VCF file per population or group and standardising each output with `selscan norm`.

tidygensel and gensel ran every analysis with 1 and 8 threads, and iHS on the sample of 500,000 haplotypes also with 4 threads. selscan ran every analysis with 8 threads. It ran with 1 thread only for phased iHS on chromosome 19, phased XP-nSL on chromosome 1 and the windows, because single-threaded runs on the larger datasets are long. They took selscan v2.1 from one hour to more than half a day in the benchmark of Rahman et al. (2025). We recorded wall-clock time and peak allocated memory. Each analysis was repeated two to five times (rehh and hapbin once). When there were three or more repeats, the first was discarded as a warm-up, and we report the fastest of the others. We compare the programs on their total times, the wall-clock times of whole runs. selscan and gensel parse the VCF file on every run, which their total times include. tidygensel imports each VCF file into a `gen_tibble` once, and this import is timed separately; its total time includes starting R and loading the `gen_tibble`. A first analysis therefore costs tidygensel its import plus its total time, and each further analysis of the same data only its total time. gensel and tidygensel also standardise the scores within the run, whereas selscan does so in a separate run of `selscan norm`, which its total time leaves out. The tables of the Supplementary Material also give the scan time, which leaves out reading the input. The speed summaries cover the whole chromosomes, the two simulations and the samples of at least 100,000 haplotypes; the smaller samples of the scaling series are reported in Fig. 2 only. To measure how the cost of the scan grows with 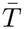, we also varied the maximum extension, with one thread, and report the scan time per scored core: from 10 to 1,000 loci for phased nSL on the window of chromosome 19, and from 50 kb to 5 Mb for phased iHS on the simulated sweep, without selscan, which takes hours per point there (Fig. 3). The windows are reported in Fig. 4 only. We checked on every analysis that the outputs of gensel and tidygensel were identical.

**Figure 2:**
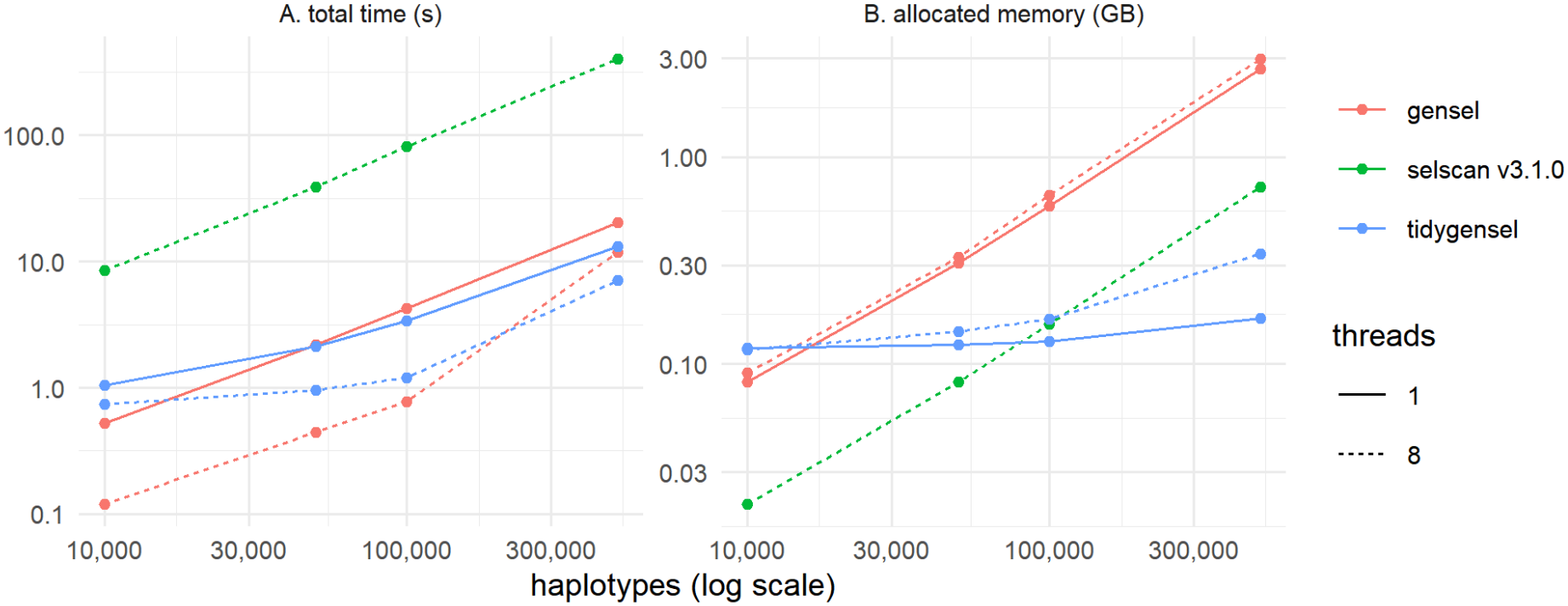
Scaling of total time (A) and peak allocated memory (B) with the number of haplotypes (msprime simulations, 10,000 to 500,000 haplotypes, 11,000 to 12,000 loci after filtering on allele frequency; phased iHS), for tidygensel and gensel with 1 and 8 threads and selscan v3.1.0 with 8, as in Fig. 3 of Rahman et al. (2025). The total time of selscan and gensel includes parsing the VCF file; that of tidygensel starts from an existing `gen_tibble` (its one-off import is in Table S5 in Supplementary Material). Memory is sampled every 0.2 s; for gensel’s runs shorter than that (8 threads, 10,000 haplotypes), it is the peak resident memory.

**Figure 3:**
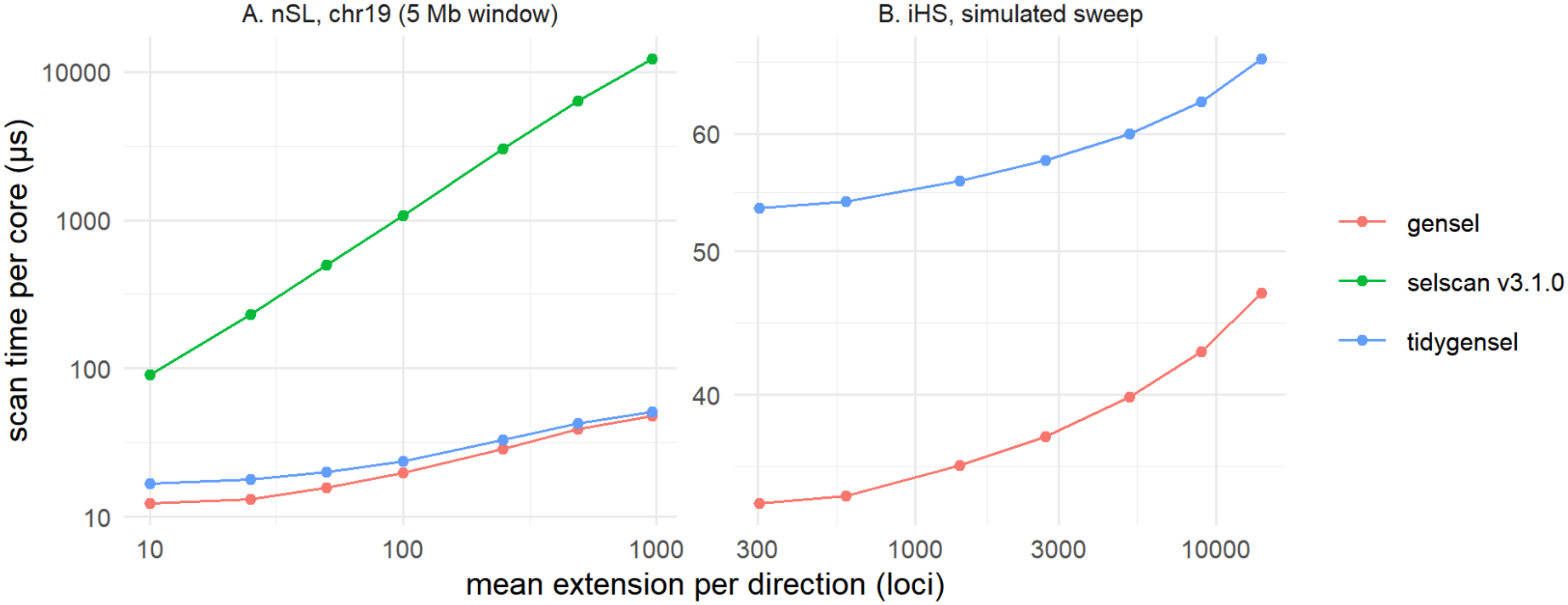
Scan time per scored core (one thread; the time of the scan alone, without reading the VCF file or loading the `gen_tibble`) against the mean number of loci crossed by the extension (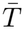), varied through the maximum extension: (A) phased nSL on 5 Mb of chromosome 19, maximum extension 10 to 1,000 loci; (B) phased iHS on the simulated sweep, 50 kb to 5 Mb (tidygensel and gensel only; selscan takes hours per point there at one thread). The time per core of selscan grows about in proportion to 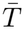, those of gensel and tidygensel far more slowly (Section 3.2).

**Figure 4:**
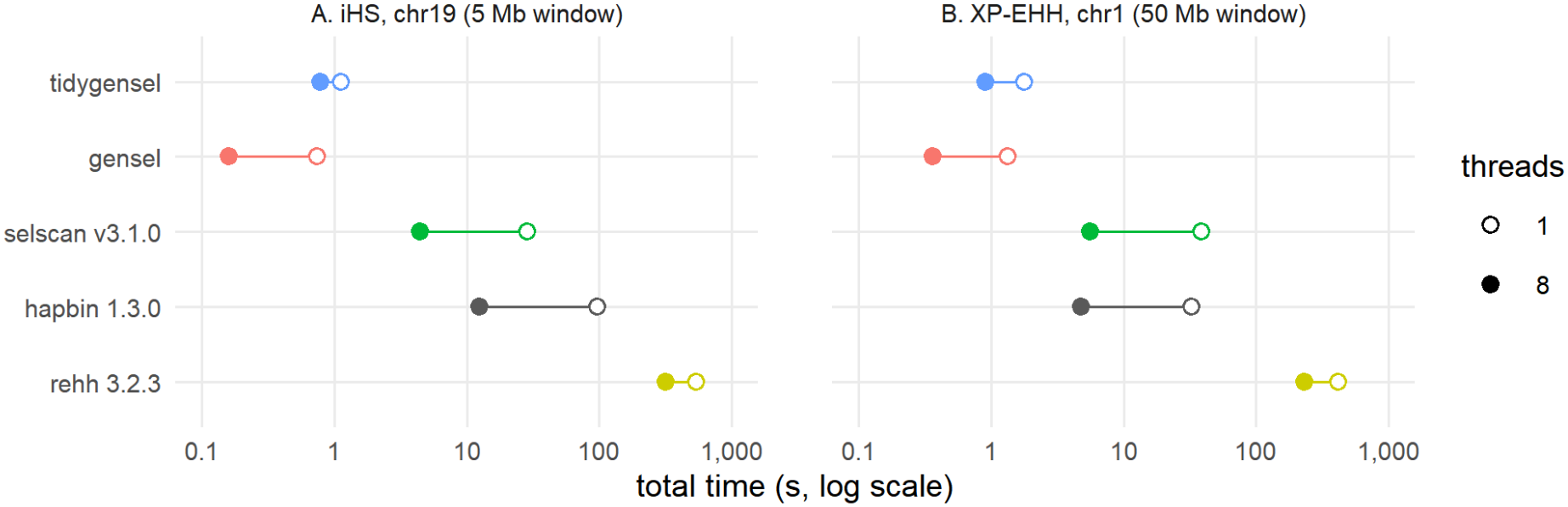
Total time of the five programs on the small windows, with 1 thread (open circles) and 8 threads (filled circles): (A) phased iHS on 5 Mb of chromosome 19 with all 3,202 individuals; (B) phased XP-EHH on 50 Mb of chromosome 1, CEU against CHB. The total time includes reading the input, except for tidygensel, which starts from an existing `gen_tibble` (its one-off import is in Table S5 in Supplementary Material). Each point is the fastest repeat (rehh and hapbin ran once).

All runs were made on one otherwise idle desktop computer (Intel Core i9-13900 with 8 performance and 16 efficiency cores, 125 GB of memory, Ubuntu 24.04, GCC 13.3, R 4.5.2). Single-threaded runs were pinned to one performance core and 8-thread runs to the eight performance cores, and the efficiency cores were not used. tidygensel (0.1.1) and tidypopgen (1.1.0.9027) were installed with R’s default optimisation (`-O2`), gensel (0.1.0) was built in CMake’s release mode (`-O2`), and selscan, rehh and hapbin were their release versions. S4 in Supplementary Material gives the full design of the benchmark.

## 3 Results

### 3.1 tidygensel and gensel reproduce selscan

On selscan’s example data, tidygensel gave the same results as the latest version of selscan, v3.1.0, at every core where EHH is defined, for every statistic, phased and unphased: the same scored loci, and the same integrals and scores to the precision printed by selscan (Table S1 in Supplementary Material). This also held on the variants of the data that exercise the rules the defaults do not (Section 2.11). The two programs differ only at cores where EHH is undefined, which tidygensel does not score (Section 2.2). In the unphased example data with 25 individuals, these are most of the iHS and nSL cores: tidygensel scored 2,200 unphased iHS cores, and v3.1.0 3,346 more, all with at most one individual homozygous for one of the alleles (S3 in Supplementary Material).

The same held on the benchmark data (Section 2.12). Over 73 comparisons, tidygensel and selscan v3.1.0 scored the same loci, except 21,218 unphased cores where EHH is undefined, and gave identical integrals and scores at all but 277 of the 27,638,810 loci they shared, where the scores differed in the last printed digit through rounding (S3 in Supplementary Material). gensel gave the same results as tidygensel, on selscan’s example data (Table S1 in Supplementary Material) as in every analysis of the benchmark, whatever the number of threads, so all the comparisons with selscan hold for gensel as well. Sanitizers and valgrind found no memory errors in either program on the small datasets of the benchmark.

The earlier versions of selscan, v2.0.0 and v3.0.1, differ from v3.1.0, and from tidygensel, where v3.1.0 changed selscan’s rules (Tables S1 and S2 in Supplementary Material). For example, v3.0.1 matched tidygensel at only 430 of the 5,374 phased nSL loci, because it applied the EHH cutoff to nSL; both earlier versions built the haplotypes of the XP statistics with the loci that are monomorphic in the pooled sample, which changed 11% of the XP-EHH scores and 25% of the XP-nSL scores; and both stopped iHH12 on the EHH of all haplotypes rather than on EHH12, and no iHH12 score was identical. Comparing the versions, and their code, revealed further differences, several of which do not appear on these data (Table S2 in Supplementary Material). Most of the differences between v2.0 and v3.0.1 appear to be side effects of the rewrite of selscan for version 2.1, which was checked against v2.0 by correlation (Rahman et al. 2025). v3.1.0 resolved them, in each case as the published definitions do (Rahman et al. 2026), and tidygensel and gensel follow these conventions.

### 3.2 Performance

We summarise the benchmark here; S5 and Tables S3 to S6 in Supplementary Material give the full results. We compare total times, the wall-clock times of whole runs (Section 2.12). Over the 38 analyses of whole chromosomes, of the two simulations and of samples of at least 100,000 haplotypes that the three programs ran with eight threads, a whole run of gensel was 10 to 420 times faster than one of selscan v3.1.0 (median 27), and one of tidygensel, from an existing `gen_tibble`, 7.9 to 370 times faster (median 25; Tables S3 and S4 in Supplementary Material). Counting the one-off import of the VCF file into a `gen_tibble` (Table S5 in Supplementary Material), a single analysis in tidygensel was 2.7 to 91 times faster than in selscan (median 6.7). For phased iHS on chromosome 19 (6,404 haplotypes), for instance, a whole run took 6.8 s with one thread and 2.3 s with eight in tidygensel, and 9.5 s and 1.9 s in gensel, against 7.2 min and 1.1 min in selscan. The largest of these samples end the scaling series of Fig. 2, which runs from 10,000 to 500,000 haplotypes. With 500,000 haplotypes, phased iHS was faster with four threads than with eight, in tidygensel as in gensel, because the PBWTs of eight chunks running at once no longer fit in the processor’s cache (S5 in Supplementary Material).

The speed-ups depended on how far EHH extends. They were largest for iHS and iHH12 on the simulated sweep, where EHH extends over hundreds to thousands of loci (a whole run of phased iHS with eight threads took 11.1 min in selscan, against 1.6 s in gensel and 1.8 s in tidygensel), and smallest for nSL and the cross-population statistics, most of which have short extensions (Tables S3 and S4 in Supplementary Material). Across the analyses, the speed-up of tidygensel grew with the mean number of loci crossed by an extension in each direction, 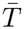 (Section 2.10; correlation of their logarithms, 0.86), which ranged from 56 loci to 5,173 on the simulated sweep. Fig. 3 isolates the scan, leaving out reading the input, as 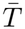 was varied through the maximum extension. The scan time per core of selscan grew about in proportion to 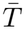, whereas those of gensel and tidygensel grew far more slowly: on the window of chromosome 19, a 96-fold rise in 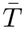 made a core 134 times as long in selscan, and 3.1 times as long in tidygensel. On the simulated sweep, a 47-fold rise in 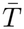 added only 26% to the time per core of tidygensel (S5 in Supplementary Material).

Analysing a sample population by population, as is usual, multiplies the runs of selscan: iHS and nSL in each of the 26 populations of chromosome 19 took 9.2 min with selscan, most of it spent writing one VCF file per population, against 11 s with gensel and 19 s with tidygensel, import included (Table S6 in Supplementary Material). On the small windows, the whole runs of rehh and hapbin took 18 to 480 times as long as those of tidygensel from an existing `gen_tibble`, with one thread (Fig. 4). This speed comes at some cost in memory: tidygensel and gensel used more memory than selscan in nearly all single-population analyses of the real chromosomes (up to 1.0 GB for tidygensel and 1.7 GB for gensel, against 0.6 GB for selscan, on chromosome 1), but less for the cross-population statistics (Tables S3 and S4 in Supplementary Material).

## 4 Discussion

The cost of EHH-based scans has so far been dominated by the extension of haplotypes from each core, a cost that grows with the extent of haplotype homozygosity. The PBWT removes this dependence. Because a sweep keeps the haplotypes sorted by their sequences read backwards from the current locus, the match length of every pair of haplotypes at a core is available implicitly, as the minimum of *M* − 1 adjacent match lengths, and the monotone stack turns these into the exact EHH curve in *O*(*M*) operations. The loci over which EHH extends are visited once per direction for the whole chromosome, rather than once per core, so the cost of a core hardly depends on how far its haplotypes extend. Discarding the edges beyond the decay of EHH adds some of the adaptivity of extension: when EHH decays within a few loci, a core costs little more than one pass over its adjacent match lengths, and when it extends over *T* loci, the only cost that grows with *T* is the scan of a bitset of about *T* /64 words. The statistics are not approximated: the curves are exact, and selscan’s rules are applied to them exactly, so both programs reproduce the output of selscan v3.1.0 to its printed precision wherever EHH is defined.

The advantage of the PBWT is largest when extensions are long in number of loci: dense sequence data, populations with extensive linkage disequilibrium (bottlenecked or inbred populations, domesticated species, selfing organisms), regions of low recombination, strong sweeps, and generous maximum extensions. The advantage is smallest when EHH decays within a few loci, where extension-based methods also cost *O*(*M*) per core, and for nSL and XP-nSL, whose extension is limited to 100 loci by default. It is also reduced at rare variants: each step of selscan 2.1 costs time proportional to the number of haplotypes that carry the derived allele (Rahman et al. 2025), whereas a PBWT update always touches all *M* haplotypes. Cross-population scans, which use all segregating loci without filtering on allele frequency and so keep rare variants, could therefore gain less than single-population scans, by a factor of the order of the mean derived allele frequency of the loci crossed. In the benchmark, the speed-ups of gensel were indeed smaller for the cross-population statistics than for the single-population ones at a similar 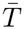. With eight threads, its whole runs were 18 times faster than those of selscan for phased XP-EHH on chromosome 1 (404 haplotypes, 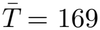), against 31 times for phased iHS on the same chromosome (5,006 haplotypes, 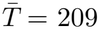).

The gain is therefore not only that an existing calculation runs faster: it widens the range of analyses that can realistically be performed. A whole run of phased iHS on chromosome 1 of the 1000 Genomes Project took seconds with eight threads, against minutes with selscan, so that large samples, whole genomes, and every population or pair of populations of a sample can be scanned routinely (Table S6 in Supplementary Material). This matters as sequenced samples grow, from biobanks of hundreds of thousands of genomes (Bycroft et al. 2018; UK Biobank Whole-Genome Sequencing Consortium 2025) to large samples of non-model species, such as the malaria vector *Anopheles gambiae* (Anopheles gambiae 1000 Genomes Consortium 2017).

Because the cost of a scan is predictable, close to *O*(*ML*) whatever the haplotype structure of the data, it also stays low around strong sweeps, where extension is slowest. Speed matters most for simulation-based approaches, such as the machine-learning classifiers of sweeps, which are trained on many simulated datasets (Schrider and Kern 2016; Schrider and Kern 2018; Flagel et al. 2019) and can use EHH-based statistics as features (Rahman et al. 2025): for the same computing time, more simulations, for instance with msprime (Baumdicker et al. 2022) or SLiM (Haller and Messer 2019), can be summarised, and larger parameter spaces explored. Several complementary statistics (iHS, nSL, iHH12 and their cross-population counterparts, phased or unphased), which are often combined to detect and localise selection (Grossman et al. 2010), can likewise be computed on the same data, as can analyses with large maximum extensions or without a cutoff, which are expensive with extension. Whether such larger analyses improve the detection of selection remains to be shown, but they no longer have to be ruled out on computational grounds.

The method has limitations. Like selscan, it requires complete data: missing genotypes have to be filtered out or imputed beforehand (gensel can drop the sites with missing genotypes as it reads them). Phased statistics require phased data, and phasing errors shorten haplotypes for all methods; the unphased statistics avoid phasing but have less power (Szpiech 2024). In small samples, many unphased cores have fewer than two individuals homozygous for one of the alleles, so that EHH is undefined, and they are not scored. On selscan’s example of 25 individuals, tidygensel scored 2,200 unphased iHS cores, where selscan v3.1.0 scored 5,546. selscan’s scores at the other cores reflect the convention that sets EHH to 1 at the core more than the data, since they rest on a single homozygous individual, or none. Memory per sweep is linear in the number of haplotypes and loci, but each chunk that runs at once holds its own PBWT. tidygensel needs the genotypes in a tidypopgen file-backed matrix (one byte per diploid genotype), and gensel holds those of one chromosome in memory. With several threads and a single task (one population on one chromosome), each chunk of a sweep first advances its own PBWT over the loci within the maximum extension of its first core, which adds work, and with very large samples the PBWTs of the chunks that run at once outgrow the processor’s cache: with 500,000 haplotypes, phased iHS was faster with four threads than with eight (Section 3.2). A sweep visits every locus used to build haplotypes, so the EHH of a few focal loci is better computed with `ehh_decay()`, which extends from each of them directly. Finally, for iHH12, reading the second largest group from the bitset of group sizes can cost up to *O*(*M*/64) per step of the curve, which could matter for very large samples.

The two front ends serve different workflows. tidygensel is designed for a tidy R workflow (Wickham et al. 2019). Genotypes are handled as `gen_tibble` objects of tidypopgen (Carter et al. 2026), filtered and grouped with dplyr verbs, and scanned in place, without exporting files for an external program. Scans return tibbles aligned with the loci table, ready for standardisation, window analyses and plotting. gensel is designed for pipelines outside R, such as scans of many simulated datasets or of genomes on a computing cluster. It reads VCF files directly, analyses each population of a sample file, and writes tab-separated files. The options it shares with selscan have the same names and defaults. Since it standardises the scores across all the chromosomes of a run, a genome is best scanned in a single run.

Several extensions follow naturally from the same machinery. Since the minima property holds for any subset of haplotypes, a single pooled PBWT with one prefix count per population could give, in one sweep, every pairwise XP statistic (which uses all segregating loci without filtering on the frequency in each population) and unfiltered per-population curves, such as the site-specific EHH used by Rsb (Tang et al. 2007). Other statistics derived from EHH, such as windowed haplotype statistics, could likewise reuse the stack pass. Support for missing data and for haploid samples, and normalisation against neutral simulations, as in selscan’s `norm` (Rahman et al. 2026), would also be useful. The analyses that only tidygensel offers, EHH decay around a focal locus and windows enriched in extreme scores, could be added to gensel.

## Data and code availability

tidygensel and gensel are free software (GPL-3), available at https://github.com/EvolEcolGroup/tidygensel and https://github.com/EvolEcolGroup/gensel. A precompiled version of tidygensel is available from R-universe (https://evolecolgroup.r-universe.dev/tidygensel). It can be installed in R, together with its dependencies, with the following command.

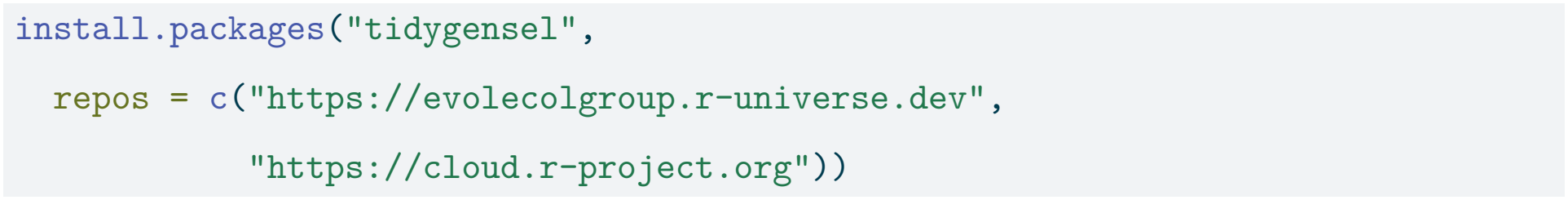

The shared C++ code is in the `src/` directory of tidygensel, and gensel includes tidygensel as a git submodule, pinned to the commit whose code it compiles. The versions used in the paper will be uploaded to Zenodo upon final acceptance. The scripts of the benchmark are in the `paper/benchmark` directory of the repository, with the runner of the final timings in `dev_notes/benchmark/run_retime.sh`; the summary files of the runs (timings, memory, and the comparisons of the outputs), from which the tables and figures of this paper are drawn, are in `dev_notes/benchmark/`. This manuscript, including the code that draws Fig. 1, is in `paper/`.

The selscan example data are distributed with selscan (https://github.com/szpiech/selscan, GPL-3); the scripts that prepare them and the selscan outputs used for validation are in `data-raw/selscan/` and `tests/testthat/` of the repository. The tests that compare gensel with tidygensel are in the `tests/` directory of gensel. The 1000 Genomes Project data are available from https://www.internationalgenome.org.

## Acknowledgements

Claude Opus was used to implement the algorithms in C++ and R, and to validate the results, as well as to verify the mathematical derivations and formalise some of their steps. Claude Opus and Gemini Neon were used to collate the results of the benchmarks, to generate the figures, and to improve the grammar and clarity of the manuscript. The definitions, defaults and conventions of the statistics in tidygensel and gensel follow selscan, and we are grateful to its authors, Zachary A. Szpiech, Ryan D. Hernandez, Amatur Rahman and T. Quinn Smith, for making it, its documentation and its example data freely available; the description of selscan 3 by Rahman et al. (2026) was the reference for the definitions, and the selscan example data were used for validation. The VCF reader of gensel is adapted from the VCF parser of tidypopgen (for which AM is the maintainer). AM is supported by UK Research and Innovation (grant no. UKRI6329). J-XH is supported by the National Natural Science Foundation of China (32602128) and the China Scholarship Council (202506290172).

