## Supplementary Material for "tidygensel and gensel: exact EHH-based selection scans with the positional Burrows-Wheeler transform"


Jia-Xu Han

Andrea Manica


### S1. Implementation

**Shared C++ code.** The method is implemented in C++17, with no dependency other than the standard library and, optionally, OpenMP. The code has two parts. The kernel holds everything described in the main text (Materials and Methods, sections 2.3 to 2.8): the PBWT sweeps, the EHH curves, the integrals with selscan's rules, and the parallelism. The results layer holds the rules applied around the kernel, which both programs need to give the same answers:

- the kernel parameters fixed by each statistic, for instance no cutoff for nSL and no frequency filter for XP statistics;
- the choice of the loci used to build haplotypes and of the core loci, from the allele counts of each population;
- the status of each locus, and how the statuses of the two directions combine;
- the scores computed from the integrals, and their standardisation.

The kernel's input is a column-major matrix of bytes, one byte per diploid genotype (the layout of tidypopgen's file-backed matrices, described below), with a table giving the alleles or the dosage encoded by each of the 256 byte values. The work is described as a list of tasks, one per population (or pair of populations) and chromosome. Each task gives the rows and columns of the matrix to read, the physical and genetic positions, which loci are cores, and output arrays allocated by the caller. The kernel returns, for each core and direction, the integrals and a status code. Both front ends, tidygensel and gensel, compile the kernel and the results layer unchanged. Each adds only its own input, options and output, and tests compare the outputs of the two programs (supplementary text S3).

**Kernel.** For each locus of a sweep, the kernel reads the bytes of the individuals of the task from the column of that locus, which is contiguous in memory. A single table look-up per byte gives the alleles of both haplotypes as one 16-bit value (phased data), or the genotype (unphased data).

The same pass counts the haplotypes that carry each allele, and detects missing genotypes once per locus, from the bitwise OR of the decoded values; a missing genotype stops the scan with an error. The sweep thus reads the matrix sequentially, forwards or backwards. The PBWT update fills the block of each allele through its own pointer, starting at the offset given by the counts. The branch on the allele is well predicted, since the haplotypes that carry each allele come in runs in the sorted order. At a monomorphic locus the order of the haplotypes does not change, and the update is skipped. With at least 32,768 phased haplotypes, the alleles are first packed into one bit each. The update reads them in the sorted order, that is at random, and the packed alleles stay in the first-level cache. The counts are also the sizes of the blocks of each allele at a core. The checks that a core is polymorphic, does not have too many heterozygotes and has enough haplotypes in each class therefore need no separate pass, and are made before any curve is built.

**Parallelism.** Each task has two independent sweeps, one per direction, run as OpenMP tasks (Dagum and Menon 1998). When there are fewer than two sweeps per thread, for instance for one population on one chromosome, each sweep is also split into chunks of at least 2,000 consecutive loci, which compute their cores in parallel. No core of a chunk extends beyond the maximum extension from it, so a chunk does not need the order of the haplotypes over the whole sweep before it. Each chunk starts its own PBWT, with all its divergences equal, at the first locus within the maximum extension of its first core, and advances it to that core with updates only (its warm-up), without computing anything at the cores. The order it reaches differs from that of a single pass only in matches that start before that locus, which no core of the chunk uses, so all the chunks can start at once. Together, the sweeps have one chunk per thread, or two if these warm-ups then add at most a third of the loci of a sweep. When the maximum extension does not bound the warm-ups, for instance when it is unlimited, the thread that owns a sweep instead advances a PBWT through the loci of each chunk with updates only, and launches the next chunk (up to $\lceil 4 \times \text{threads}/\text{sweeps} \rceil$ chunks), with a copy of the PBWT, as soon as its exact starting state is known. Each chunk starts its decay caps afresh, which changes only the work done (main text, section 2.5). Results are therefore identical for any number of threads or chunks. The cumulative distances and gap positions of a sweep are computed once and shared, read-only, by its chunks. Each locus has its own row in the output arrays, so threads never write to the same memory, and no R object is touched in the parallel region. Exceptions raised inside the parallel region, such as a failed memory allocation, are caught there and rethrown after it. Without OpenMP tasks (OpenMP 3.0), for instance with the OpenMP 2.0 of Microsoft's compiler, the sweeps run in a parallel loop without chunks, with the same results.

**tidygensel.** tidygensel works on `gen_tibble` objects of the R package tidypopgen (Carter et al. 2026), which store genotypes in a file-backed matrix of bigstatsr (Privé et al. 2018): one byte per diploid genotype, stored by locus (column-major) in a file that is memory-mapped, with a vector of 256 values (`code256`) translating bytes into dosages. Selecting individuals or loci never rewrites the file. tidypopgen stores phased genotypes in the same matrix, as $0|0 = 0$, $0|1 = 1$, $1|1 = 2$, missing $= 3$ and $1|0 = 4$, with a `code256` that maps byte 4 to dosage 1, and reads them directly from phased VCF files (`gen_tibble(..., phased = TRUE)`). Bytes 0 to 3 thus mean the same as in unphased data, so every tidypopgen function treats phased data as ordinary genotypes, and tidygensel recognises phased data from their `code256`. The functions `loci_ihs()`, `loci_nsl()`, `loci_xpehh()`, `loci_xpnsl()` and `loci_ihh12()` take a `gen_tibble`, grouped by population with `dplyr::group_by()` for per-population or cross-population scans. They first check that loci are sorted within chromosomes, without duplicated positions, and that a genetic map is available when needed. They then count alleles in each population in one multithreaded pass of tidypopgen, which gives the allele frequencies and the missing genotypes; a missing genotype at a locus that is used stops the scan with an error. From these counts, the results layer selects the loci used to build haplotypes (minor allele frequency at least a threshold, 0.05 by default, as in selscan; for XP statistics, the loci that segregate in the pooled sample) and the core loci. The functions build the tasks, and pass the kernel the address of the memory-mapped file, obtained from bigstatsr through Rcpp (Eddelbuettel and François 2011), so that the genotype matrix is never copied into memory. After the scan, they return a tibble with one row per locus (and population), aligned with the loci table. It holds the integrals, the unstandardised and standardised scores, and a status that explains why a locus has no score: not a core, chromosome end, gap, too many heterozygotes, too few haplotypes for EHH to be defined, or a null integral. `standardise_by_freq()`, `windows_extreme_scores()` (windows enriched in extreme scores, as selscan’s `norm --bp-win`; Rahman et al. (2026)) and `ehh_decay()` (EHH around a focal locus) complete the workflow.

**gensel.** gensel is a command-line program (`gensel ihs|nsl|ihh12|xpehh|xpnsl [options]`) that reads VCF files directly, plain, gzipped or bgzipped, one chromosome at a time (Manica 2026). Its streaming parser is adapted from the VCF parser of tidypopgen. Only biallelic SNPs are used, and the other sites are skipped and counted in a log. The data are treated as phased only if every genotype, homozygous ones included, is written with `|`. A single genotype written with `/` therefore makes the data unphased, and the unphased statistics are then computed. Allele counts are computed per population while a chromosome is read, and the genotypes of the sites used by at least one population are stored in memory, in the same one-byte encoding as tidygensel.

Only one chromosome is held at a time, and no intermediate file is written. Populations are given by a file of sample labels. XP statistics take two populations of one VCF file, or two VCF files with the same sites. Genetic maps are read in selscan's format, or physical distances are used instead. A missing genotype at a site that is used stops the run with an error naming the site; an option drops such sites instead. The raw scores of all chromosomes are kept, and standardised across the whole run at the end. They are written as tab-separated files with the same columns as the corresponding tidygensel functions, with a log of the parameters and of the number of sites read, skipped, retained and scored, and of the loci left without a score, by reason. gensel is built with CMake, and includes tidygensel as a git submodule pinned to a given commit, from which it compiles the shared C++ code. On x86-64 processors, it builds with the assembler's mitigation for the Intel “jump conditional code” erratum (`-Wa,-mbranches-within-32B-boundaries`). On the processor we tested, this avoided changes in speed of up to 8% that depended only on where the linker placed the kernel's hot loops. An R package cannot set this option portably. Table 2 of the main text compares the two front ends.

### S2. Complexity

A sweep costs $O(M)$ per locus for decoding the genotypes and updating the PBWT. At a core, the offset of the maximum extension is found by binary search in $O(\log L)$, and the pass that selects the edges at or below the cap $c$ costs $O(M)$. The stack pass then costs $O(K)$, where $K \leq M - 1$ is the number of edges kept, reading the events $O(K + c/64)$, and finding the stopping offsets and the integrals $O(K)$, since a curve has at most $K$ steps. For the curves whose cap is a bound (XP statistics and iHH12; main text, section 2.5), a single attempt always suffices, so a scan costs $O(L(M + \bar{c}/64 + \log L))$ per direction, where $\bar{c}$ is the mean cap over cores. For iHS, whose cap is a guess, each failed attempt repeats the $O(M)$ selection pass with a cap of $4c + 64$, at most $O(\log T_{\max})$ times (the scans of the bitset form a geometric series, whose total is of the order of the last one). In practice the mean number of attempts is close to 1 (about 1.2 on our synthetic data), and the cost is again $O(L(M + \bar{c}/64))$ per direction, against $O(ML\bar{T})$ for extension-based methods (Rahman et al. 2025). The ratio between the two is of the order of the mean number of loci over which EHH is followed, $\bar{T}$, which can reach hundreds or thousands of loci in sequence data with the default maximum extension of 1 Mb (in our benchmark, $\bar{T}$ ranged from 56 loci, for unphased XP-nSL, to more than 5,000, for phased iHS on the simulated sweep; supplementary text S5). For iHH12, building and merging the groups of a core costs $O(M + c)$ when the cap $c \leq 8M + 64$ (counting sort), and $O(M \log M)$ otherwise (comparison sort). Reading the second largest group adds, at each of the $S \leq \min(M, c + 1)$ steps of the curve, a scan of the bitset of group sizes, of at most $M/64$ words: $O(SM/64)$ in the worst case, when one common haplotype coexists with many small groups that merge at different offsets.

Memory per sweep is $O(M)$ for the PBWT (the order, the divergence array and the two scratch arrays of the update, 16 bytes per haplotype), the decoded locus, and the edges and stack of a core. A sweep also holds $O(L)$ per-locus arrays: the cumulative physical and scaled distances and the position of the last long gap before each locus (20 bytes per locus). These are computed once per sweep and shared by the chunks of the sweep. The event accumulators (one per active sweep or chunk) grow on demand by doubling to cover the largest cap used, at 8 bytes plus 1 bit per offset (32 bytes plus 1 bit for XP statistics). Each chunk of a sweep has its own PBWT, and with an unlimited maximum extension a chunk waiting to start holds its own copy of the order and divergences. The output arrays, allocated by the caller, hold a few values per locus and direction. In tidygensel, the genotypes remain in the memory-mapped file, whose pages are read sequentially by each sweep. gensel holds the genotypes of one chromosome in memory, one byte per genotype, much as extension-based tools hold the haplotype matrix (as bitsets in selscan 2.1; Rahman et al. (2025)).

### S3. Validation

We validated the two programs in four ways. First, the tests of tidygensel include an independent, deliberately simple R implementation of selscan's rules, which extends haplotypes from each core one locus at a time, recomputes the groups of identical haplotypes and EHH from their counts, and applies the stopping, gap, extension and truncation rules within the loop, as selscan does. It also applies the rule for cores where EHH is undefined (main text, section 2.2). tidygensel agrees with it to a relative tolerance of $10^{-10}$ for all statistics, phased and unphased, over a grid of parameter values (EHH cutoff, minimum minor allele frequency, inclusion of low-frequency loci, truncation, alternative EHH definition, gap scale, maximum gap and maximum extension), on simulated data with several chromosomes and populations. It also agrees on random small datasets (1–30 loci, 1–25 individuals) with parameters chosen to exercise edge cases: 90 combinations of datasets and parameters for iHS, nSL, XP-EHH and XP-nSL, and 60 for iHH12. Second, we compared tidygensel with the binaries of selscan v2.0.0, v3.0.1 and v3.1.0 (Szpiech et al. 2026) on the example data distributed with selscan, with default parameters: a single population of 50 haplotypes and 8,324 loci, and two populations of 124 haplotypes and 12,920 loci (the first 124 haplotypes of each population of the second example). For unphased statistics, consecutive haplotypes were paired into diploid genotypes. We also compared tidygensel with v3.1.0 on variants of these data that exercise rules the defaults do not: phased iHS, nSL and iHH12 on a map with intervals longer than the gap scale and the maximum gap; the alternative EHH (`--alt`); `--keep-low-freq` with 300 loci made monomorphic; loci at a frequency exactly equal to `--maf`; and XP statistics from phased and unphased VCF files. Third, the tests check that results do not depend on the number of threads or of chunks per sweep. Fourth, gensel's tests compare its outputs with tidygensel's at every locus. Its regression tests use selscan's example data and run without R. An end-to-end test runs both programs on data generated on the fly, for every statistic, phased and unphased, with several parameter sets, chromosomes and populations, and with XP input from one or two VCF files. It also checks that gensel's output does not depend on the number of threads and chunks.

Table S1 gives the agreement between tidygensel and the three versions of selscan on the example data, and Table S2 lists the differences that we found between these versions. The rest of this section gives the detailed results of these comparisons, which section 3.1 of the main text summarises.

**Agreement with selscan v3.1.0 on the example data.** tidygensel gave the same results as v3.1.0 at every core where EHH is defined: the same scored loci, and the same integrals and scores to the precision printed by selscan, for every statistic, phased and unphased (Table S1). This held for phased iHS (4,782 loci), nSL (5,374), XP-EHH and XP-nSL (12,737), and iHH12 (5,392 and 4,576 loci in the two samples), and for unphased XP-EHH and XP-nSL (12,831 loci). It also held on the variants of the data described above: with intervals longer than the gap scale and the maximum gap, with the alternative definition of EHH (phased and unphased), with `--keep-low-freq`, with loci at a frequency equal to `--maf`, and for XP statistics read from phased and unphased VCF files.

The only cores where the two programs differ are those where EHH is undefined. In the unphased example data with 25 individuals, most iHS and nSL cores have fewer than two individuals homozygous for one of the alleles: tidygensel does not score them (main text, section 2.2), and scored 2,200 iHS and 2,161 nSL cores, at which it matched v3.1.0 exactly. v3.1.0 scored 3,346 and 3,248 more, all of them cores with at most one homozygous individual in a class (with `--alt`, which defines EHH for a single homozygous individual, tidygensel scored 3,175 unphased iHS and 3,283 nSL cores, all identical to v3.1.0).

**Agreement on the benchmark data.** The same held on the benchmark data (supplementary text S4). Over 73 comparisons (every dataset, statistic and phasing with `--trunc-ok`, and the smaller datasets also without it), tidygensel and selscan v3.1.0 scored the same loci, except 21,218 unphased cores where EHH is undefined, and gave identical integrals and scores at all but 277 of the 27,638,810 loci they shared. At these, the scores differed in the last printed digit (relative difference below $5 \times 10^{-6}$, except $6 \times 10^{-5}$ on an unphased XP-EHH score of $-5 \times 10^{-7}$). For XP-EHH on chromosome 1, which accounts for most of them, we checked that the integrals were identical, so that the differences come from rounding the logarithm of a ratio close to one.

gensel and tidygensel gave identical results in every analysis of the benchmark, whatever the number of threads: the same scored loci, and every value equal to the 10 significant digits that gensel writes. Address and undefined-behaviour sanitizers and valgrind found no memory errors in either program on the small datasets of the benchmark.

**Earlier versions of selscan.** The earlier versions differ from v3.1.0, and from tidygensel, where v3.1.0 changed selscan's rules (Tables S1 and S2). Phased iHS matched v3.0.1 at every locus, and v2.0.0 at all but 56, exact ties between EHH and the cutoff (EHH equal to 0.05, for a core allele carried by 40 or 41 of the 50 haplotypes), which v2.0.0 resolves differently because it sums floating-point quotients. Phased nSL matched v2.0.0 at every locus, but v3.0.1 at only 430 of the 5,374 loci, because that version stopped integrating each allele when its EHH fell below `--cutoff`. Unphased nSL matched v3.0.1 at every locus, but v2.0.0 at only 998 of the 2,161 loci, because that version stopped integrating the complementary curves when the individuals of both homozygous classes were all distinct. Phased XP statistics scored the same loci as v3.0.1, but 11% of the XP-EHH scores and 25% of the XP-nSL scores differed from both v3.0.1 and v2.0.0, which used the loci that are monomorphic in the pooled sample to build the haplotypes. v3.0.1 also skipped most unphased XP cores, and with VCF input it dropped 10 phased XP loci and changed 21% of the XP-EHH scores and 29% of the XP-nSL scores, relative to its own results from `.hap` input. iHH12 differed from v3.0.1 and v2.0.0 at every locus, since both stopped when the EHH of all haplotypes, which decays before EHH12, reached the cutoff. v3.0.1 therefore scored 85 and 55 more cores in the two samples, at which EHH12 extends to the chromosome end. v2.0.0 also reports only the upstream half of iHH12, and integrates the complementary curves of unphased iHS with a unit distance instead of the genetic distance (both fixed in v2.0.3). gensel gave the same results as tidygensel in all these comparisons: the same statuses at every locus, and the same values to the 10 significant digits that gensel writes. All the comparisons with selscan therefore hold for gensel as well.

Comparing the versions of selscan, and their code, revealed other differences, several of which do not appear on these data; Table S2 lists them with the choice made in tidygensel and gensel. tidygensel and gensel also follow selscan v3.1.0 in stopping the extension of iHS and nSL with

`--alt` once all haplotypes are distinct.

**Table S1.** Agreement between tidygensel and three versions of selscan on selscan's example data (default parameters; selscan read its `.hap` format for the phased statistics and VCF files for the unphased ones). Data: number of haplotypes (phased) or individuals (unphased) in each population. Loci are counted as identical when the two integrals and the unstandardised score agree to the precision printed by selscan (relative difference below $10^{-4}$); r: Pearson correlation of the unstandardised scores. Cores where EHH is undefined: cores with fewer than two individuals homozygous for one of the alleles, which tidygensel does not score (main text, section 2.2). gensel gives the same results as tidygensel at every locus.

| Statistic | Data | Scored loci | selscan v3.1.0 | selscan v3.0.1 | selscan v2.0.0 |
| --- | --- | ---: | --- | --- | --- |
| iHS | phased, 50 | 4,782 | 4,782 / 4,782 identical | 4,782 / 4,782 identical | 4,726 / 4,782 identical (56 exact ties with the cutoff) |
| nSL | phased, 50 | 5,374 | 5,374 / 5,374 identical | 430 / 5,374 identical, same loci (EHH cutoff applied to nSL); r = 0.997 | 5,374 / 5,374 identical |
| XP-EHH | phased, 124 + 124 | 12,737 | 12,737 / 12,737 identical | 11,332 / 12,737 identical, same loci (pooled-monomorphic loci used); r = 1.000 | 11,332 / 12,737 identical (as v3.0.1); also scores the 35 pooled-monomorphic loci |
| XP-nSL | phased, 124 + 124 | 12,737 | 12,737 / 12,737 identical | 9,517 / 12,737 identical, same loci (as XP-EHH); r = 1.000 | 9,517 / 12,737 identical (as v3.0.1); +35 as XP-EHH |
| iHH12 | phased, 50 | 5,392 | 5,392 / 5,392 identical | none identical (stops on the EHH of all haplotypes); scores 85 more cores | upstream half only; stops on the EHH of all haplotypes |
| iHH12 | phased, 124 | 4,576 | 4,576 / 4,576 identical | none identical (as above); scores 55 more cores | not compared |
| iHS | unphased, 25 | 2,200 | 2,200 / 2,200 identical; v3.1.0 also scores 3,346 cores where EHH is undefined | 2,200 / 2,200 identical; v3.0.1 also scores 3,172 cores where EHH is undefined | not comparable (unit distance for the complementary curves, fixed in v2.0.3); also scores 1,309 cores where EHH is undefined |
| nSL | unphased, 25 | 2,161 | 2,161 / 2,161 identical; v3.1.0 also scores 3,248 cores where EHH is undefined | 2,161 / 2,161 identical; v3.0.1 also scores 3,248 cores where EHH is undefined | 998 / 2,161 identical (r = 0.998; complementary curves stopped with the homozygous ones); also scores 1,265 cores where EHH is undefined |

| Statistic | Data | Scored loci | selscan v3.1.0 | selscan v3.0.1 | selscan v2.0.0 |
|---|---|---:|---|---|---|
| XP-EHH | unphased, 62 + 62 | 12,831 | 12,831 / 12,831 identical | 1,882 / 5,051 identical; v3.0.1 skips most cores | 12,162 / 12,831 identical; +35 as above |
| XP-nSL | unphased, 62 + 62 | 12,831 | 12,831 / 12,831 identical | 1,341 / 5,051 identical; v3.0.1 skips most cores | 11,527 / 12,831 identical; +35 as above |

**Table S2.** Differences between selscan versions found by comparing their outputs and code, and the behaviour of tidygensel and gensel. The rows for v3.1.0 were checked on selscan's example data and its variants (supplementary text S3), except the `norm` row, taken from its code and release notes. In addition, the documentation of the earlier versions states that XP-nSL has no cutoff and that nSL extends over 200 loci, whereas the code of all three versions, and the manual of v3.1.0, apply the pooled EHH cutoff to XP-nSL and extend nSL over 100 loci by default, as tidygensel and gensel do.

| Behaviour | selscan v2.0 | selscan v3.0.1 | selscan v3.1.0 | tidygensel and gensel |
|---|---|---|---|---|
| Ties between EHH and the cutoff | EHH as a sum of floating-point quotients | exact ratio | exact ratio | exact ratio |
| EHH cutoff for phased nSL | none | `--cutoff` applied | none | none |
| Complementary curves of unphased nSL | stop when both homozygous classes are all distinct | integrated until all individuals are distinct | as v3.0.1 | as v3.0.1 |
| `--max-gap` for phased iHS and nSL | applied | not applied | applied | applied |
| `--alt` normalisation of iHS | $m^2$ | $\binom{m}{2} + m$ ($m^2$ for XP-EHH) | $m^2$ | $m^2$ |
| `--alt`, iHS and nSL: extension stops when all haplotypes (unphased: individuals) are distinct | not compared | not compared | yes | yes |
| EHH decaying at the last locus of a chromosome | scored | skipped (chromosome end checked before the cutoff) | scored | scored |
| Loci whose minor allele frequency equals `--maf` | removed | kept | kept | kept |
| Phased cores with minor allele count 1 | scored | skipped | skipped | not scored: EHH undefined (scored with `--alt`) |

| Behaviour | selscan v2.0 | selscan v3.0.1 | selscan v3.1.0 | tidygensel and gensel |
|---|---|---|---|---|
| XP: loci monomorphic in the pooled sample | used to build haplotypes, and scored | used to build haplotypes, not scored | not used | not used |
| XP from VCF input | as from `.hap` | drops loci at a pooled allele frequency of 0.5, changes other values | as from `.hap` | (gensel reads VCF files) |
| Unphased XP cores | scored | most skipped | scored | scored |
| Unphased iHS, complementary curves | unit distance (v2.0.0; fixed in v2.0.3) | genetic distance | genetic distance | genetic distance |
| Unphased cores with fewer than two individuals homozygous for an allele | skipped if none (check present in one direction only), scored if one | scored | scored | not scored: EHH undefined (with `--alt`, scored if one) |
| iHH12: curve that stops the extension | EHH of all haplotypes | EHH of all haplotypes | EHH12 | EHH12 |
| iHH12 integral | upstream half only (v2.0.0; fixed in v2.0.3) | both directions; gap scale applied twice | both directions | both directions |
| `norm` of XP statistics: loci where population A carries only the derived allele | left out of the mean and variance, and printed with the value of the previous locus | as v2.0 | included | included (genome-wide over all scored loci, Eq. 15 of Rahman et al. (2026)) |

### S4. Benchmarks

The benchmark replicated the design of Rahman et al. (2025) and compared tidygensel and gensel with selscan v3.1.0, the version whose rules they follow (main text, section 3.1). This version is reported to load VCF files 13 to 24 times faster than v3.0.x, and to compute iHS 3 to 5 times and nSL about 7 times faster. The real data were chromosomes 19, 10, 6 and 1 of the 1000 Genomes Project (1000 Genomes Project Consortium et al. 2015; Lowy-Gallego et al. 2019; Byrska-Bishop et al. 2022), with 3,202 individuals for chromosomes 19 and 6 and 2,503 for chromosomes 10 and 1. The analyses were phased iHS on each chromosome, with all individuals pooled into one large sample as in Rahman et al. (2025), and XP-EHH and XP-nSL between CEU and CHB on chromosome 1, without filtering on allele frequency. The benchmark also included a neutral simulation (10,000 haplotypes) and a sweep simulation (20,000 haplotypes) made with msprime (Kelleher et al. 2016; Baumdicker et al. 2022), and the scaling of run time and memory with sample size (10,000 to 500,000 haplotypes). The other statistics, and the unphased statistics, were run on the same data. tidygensel and gensel ran every analysis with 1 and 8 threads, and iHS on the sample of 500,000 haplotypes also with 4 threads. selscan ran every analysis with 8 threads, and with 1 thread only for the single-threaded analyses of Rahman et al. (2025) on the two smaller real datasets (phased iHS on chromosome 19, phased XP-nSL on chromosome 1) and on the small windows below. Single-threaded runs on the larger datasets are long, and they took selscan v2.1 from one hour to more than half a day in the benchmark of Rahman et al. (2025). We recorded wall-clock time and peak allocated memory. Each analysis was repeated two to five times (rehh and hapbin once). When there were three or more repeats, the first was discarded as a warm-up, and we report the fastest of the others.

We compare the programs on their total times, the wall-clock times of whole runs. selscan and gensel read the same VCF files, and parse them on every run, which their total times include; the total time of tidygensel includes starting R and loading the `gen_tibble`, and the one-off import of each VCF file into tidypopgen is timed separately. A single analysis from the VCF file therefore costs tidygensel its import plus its total time, and each further analysis of the same data only its total time. gensel and tidygensel also standardise the scores within the run, whereas selscan does so in a separate run of `selscan norm`, which its total time leaves out. Tables S3 and S4 also give the scan time, which leaves out reading the input, and Fig. 3 of the main text uses it to isolate the cost of the scan: for selscan, the time it reports for the whole program minus the time it reports for loading the input; for gensel, the time it reports for the scan of each chromosome, which starts once the chromosome has been read; and for tidygensel, the call of the scan function on a `gen_tibble` already loaded. selscan's scan time also includes writing its output, and tidygensel's the standardisation of the scores, both of which gensel's leaves out. We also timed two analyses of a whole sample as users run them, from the VCF file of chromosome 19 with 8 threads: iHS and nSL in each of the 26 populations of the 1000 Genomes Project (74 to 179 individuals each), and XP-EHH between every pair of its five continental groups (490 to 893 individuals each). selscan reads one population per VCF file, so this workflow first writes one file per population or group (`bcftools +split`, in one pass), then runs selscan for each population or pair and statistic, and `selscan norm` on each output, to standardise the scores as the other two programs do. gensel scans all the populations of a sample file in one run per statistic, and each pair in one run. tidygensel imports the data once, with the population and group of each individual, and scans the grouped `gen_tibble` in one R process per statistic (one for all the pairs). Since gensel and tidygensel share the kernel, comparing them also shows what is gained by importing the data once when several statistics are computed from them. We checked on every analysis that their outputs were identical, which extends the validation of supplementary text S3 to gensel. The speed summaries cover the analyses that are a real computational challenge, on the whole chromosomes, the two simulations and the samples of at least 100,000 haplotypes; the windows, made so that rehh and hapbin can run, and the smaller samples of the scaling series, on which selscan takes seconds, are reported in the figures of the main text. To measure how the cost of a core grows with $\bar{T}$, we also varied the maximum extension, with one thread: from 10 to 1,000 loci for phased nSL on the window of chromosome 19 described below, and from 50 kb to 5 Mb for phased iHS on the simulated sweep, without selscan, which takes hours per point there (Fig. 3 of the main text).

We also compared two other implementations, rehh (Gautier et al. 2017) and hapbin (Maclean et al. 2015), as Rahman et al. (2025) do. Both are one to several orders of magnitude slower than selscan, and several of their analyses in Rahman et al. (2025) did not finish within 48 hours. We therefore timed all five programs, with 1 and 8 threads, on two windows of the real data: 5 Mb of chromosome 19 with all 3,202 individuals, and 50 Mb of chromosome 1 for CEU against CHB, the wider window compensating for the sixteen-fold smaller sample. These windows rank the five programs at a cost of hours rather than weeks of computing. On the full-size data, we compared only tidygensel, gensel and selscan. All runs were made on one otherwise idle desktop computer (Intel Core i9-13900, 8 performance and 16 efficiency cores, 125 GB of memory, Ubuntu 24.04, GCC 13.3, R 4.5.2), with single-threaded runs pinned to one performance core and 8-thread runs to the eight performance cores; we did not use the efficiency cores, on which times varied between runs. tidygensel reads each VCF file into a `gen_tibble` with tidypopgen, storing the names of the loci as integers (`names_as_int = TRUE`, as recommended for whole chromosomes), and this import is timed in the same way, with 1 and 8 threads. tidygensel (0.1.1) and tidypopgen (1.1.0.9027) were installed with R's default optimisation (`-O2`), gensel (0.1.0) was built in CMake's release mode (`-O2`), and selscan, rehh and hapbin were their release versions. All the runs were made on 9 and 10 December 2026; tidygensel 0.1.1 and gensel 0.1.0 share the same kernel.

### S5. Performance

This text gives the full results of the benchmark, which section 3.2 of the main text summarises with its Figs 2 to 4. Tables S3 to S6 follow the text.

We compare total times, the wall-clock times of whole runs (supplementary text S4). Over the 38 analyses of whole chromosomes, of the two simulations and of samples of at least 100,000 haplotypes that the three programs ran with eight threads, a whole run of gensel was 10 to

420 times faster than one of selscan v3.1.0 (median 27), and one of tidygensel, from an existing `gen_tibble`, 7.9 to 370 times faster (median 25; Tables S3 and S4). A single analysis in tidygensel, including the one-off import of the VCF file (Table S5), was 2.7 to 91 times faster than in selscan (median 6.7). A whole run of phased iHS on chromosome 19 (6,404 haplotypes, 161,871 scored loci) took 6.8 s with one thread and 2.3 s with eight in tidygensel, and 9.5 s and 1.9 s in gensel, against 7.2 min and 1.1 min in selscan: 64 and 29 times as long as in tidygensel. With eight threads, half the whole runs of tidygensel took less than 3.8 s. On the largest datasets, a whole run of phased iHS with eight threads took 5.5 s in tidygensel on chromosome 1 (against 2.7 min in selscan) and 7.4 s on the 1 Gb neutral simulation (against 14.5 min).

Reading the input takes much of these runs. selscan and gensel parse the VCF file on every run: with eight threads, selscan spent 40 s outside the scan on chromosome 1, mostly reading the VCF file, and gensel, which decompresses and parses it in parallel, 3.4 s (12 s with one thread). tidygensel imports each VCF file into a `gen_tibble` once (with eight threads, 5.4 s for chromosome 19 and 17 s for chromosome 1, against 34 s with one; Table S5), and every analysis then starts from it. On chromosome 1, loading the `gen_tibble` took 1.3 s per analysis, and the whole runs of the 5 analyses took 27 s together with eight threads (1.3 min with one), so that the import, made once, cost less than all the runs with eight threads.

The speed-ups were largest for iHS and iHH12 on the simulated sweep, where EHH extends over hundreds to thousands of loci (Table S3): a whole run of phased iHS with eight threads took 11.1 min in selscan, against 1.6 s in gensel and 1.8 s in tidygensel. They were smallest for nSL and the cross-population statistics, most of which have short extensions (at most 100 loci for nSL and XP-nSL by default). Over the 38 analyses, the speed-up of tidygensel grew with the mean number of loci crossed by an extension in each direction, $\bar{T}$ (supplementary text S2; correlation of their logarithms, 0.86), which ranged from 56 loci to 233 for phased iHS on chromosome 19 and 5,173 on the simulated sweep. Fig. 3 of the main text isolates the scan, leaving out reading the input, as $\bar{T}$ was varied through the maximum extension: the scan time per core of selscan grew 134-fold as $\bar{T}$ rose 96-fold on the window of chromosome 19, against 3.9-fold for gensel and 3.1-fold for tidygensel, which keep more edges and scan longer bitsets as the extension grows (supplementary text S2). On the simulated sweep, a 47-fold rise in $\bar{T}$ added 39% to the time per core of gensel and 26% to that of tidygensel.

With 500,000 haplotypes, a whole run of phased iHS was faster with four threads than with eight, in tidygensel (5.2 s against 7.1 s) as in gensel (9.1 s against 12 s), whereas unphased iHS, on the 250,000 genotypes, still gained from eight threads (4.4 s and 2.9 s in tidygensel). Each chunk of a sweep has its own PBWT, of 16 bytes per haplotype (supplementary text S2): with 500,000 haplotypes, those of eight chunks running at once no longer fit in the 36 MB cache of the processor, whereas those of four do, and so do those of the unphased scans, on half as many genotypes.

Analysing a sample population by population, as is usual, multiplies the runs of selscan (Table S6). From the VCF file of chromosome 19, iHS and nSL in each of the 26 populations took 9.2 min with selscan, of which most went into writing one VCF file per population, against 11 s with gensel and 19 s with tidygensel, import included. XP-EHH between the ten pairs of continental groups took 17.4 min with selscan, against 33 s with gensel and 22 s with tidygensel, which keeps the data in memory across the pairs. The three programs scored the same loci in both workflows.

On the small windows, the whole runs of rehh and hapbin took 18 to 480 times as long as those of tidygensel from an existing `gen_tibble`, with one thread (Fig. 4 of the main text). On the real chromosomes, tidygensel and gensel used more memory than selscan in nearly all single-population analyses (up to 1.0 GB for tidygensel and 1.7 GB for gensel, against 0.6 GB for selscan, on chromosome 1), and less for the cross-population statistics. On the neutral simulation, whose 10,000 haplotypes carry more than twice as many common variants as chromosome 1, tidygensel used the least (0.8 GB, against 1.9 GB for selscan and 5.9 GB for gensel).

**Table S3.** Time and allocated memory for phased iHS, on datasets that follow those of Rahman et al. (2025): scan time / total time, peak allocated memory. Total time: the wall-clock time of the whole run (supplementary text S4). Scan time leaves out reading the input: selscan’s and gensel’s parsing of the VCF file, and tidygensel’s loading of the `gen_tibble`, whose one-off import is in Table S5. $\bar{T}$: mean number of loci crossed by the extension of a core in each direction (supplementary text S2). Not run: selscan with one thread on the large datasets (supplementary text S4).

| Analysis | $\bar{T}$ | Threads | tidygensel | gensel | selscan v3.1.0 |
| --- | ---: | ---: | --- | --- | --- |
| chr19 | 233 | 1 | 5.6 s / 6.8 s, 0.28 GB | 4.7 s / 9.5 s, 0.63 GB | 6.8 min / 7.2 min, 0.19 GB |
| chr19 | | 8 | 1.1 s / 2.3 s, 0.29 GB | 0.7 s / 1.9 s, 0.64 GB | 52 s / 1.1 min, 0.19 GB |
| chr10 | 220 | 1 | 10 s / 12 s, 0.52 GB | 8.5 s / 16 s, 1.11 GB | not run |
| chr10 | | 8 | 1.8 s / 3.9 s, 0.54 GB | 1.2 s / 3.3 s, 1.12 GB | 1.4 min / 1.8 min, 0.35 GB |
| chr6 | 401 | 1 | 15 s / 17 s, 0.54 GB | 13 s / 26 s, 1.70 GB | not run |
| chr6 | | 8 | 2.6 s / 4.7 s, 0.55 GB | 1.9 s / 5.2 s, 1.71 GB | 4.3 min / 4.8 min, 0.54 GB |

| Analysis | $\bar{T}$ | Threads | tidygensel | gensel | selscan v3.1.0 |
| --- | ---: | ---: | --- | --- | --- |
| chr1 | 209 | 1 | 15 s / 18 s, 0.74 GB | 13 s / 25 s, 1.68 GB | not run |
| chr1 | | 8 | 2.7 s / 5.5 s, 0.75 GB | 1.8 s / 5.2 s, 1.70 GB | 2.0 min / 2.7 min, 0.53 GB |
| msprime, sweep | 5,173 | 1 | 3.4 s / 4.4 s, 0.16 GB | 2.2 s / 7.5 s, 0.58 GB | not run |
| msprime, sweep | | 8 | 0.8 s / 1.8 s, 0.21 GB | 0.4 s / 1.6 s, 0.59 GB | 10.8 min / 11.1 min, 0.15 GB |
| msprime, neutral | 413 | 1 | 35 s / 37 s, 0.57 GB | 32 s / 50 s, 5.87 GB | not run |
| msprime, neutral | | 8 | 5.2 s / 7.4 s, 0.60 GB | 4.3 s / 9.8 s, 5.88 GB | 13.6 min / 14.5 min, 1.85 GB |

**Table S4.** Time and allocated memory for the other statistics (as in Table S3). XP statistics: CEU (198 haplotypes) against CHB (206) on chromosome 1, at all segregating sites.

| Analysis | $\bar{T}$ | Threads | tidygensel | gensel | selscan v3.1.0 |
| --- | ---: | ---: | --- | --- | --- |
| XP-EHH, chr1 | 169 | 1 | 4.8 s / 5.8 s, 0.30 GB | 5.0 s / 6.0 s, 0.53 GB | not run |
| XP-EHH, chr1 | | 8 | 0.8 s / 1.9 s, 0.33 GB | 1.0 s / 1.6 s, 0.57 GB | 27 s / 29 s, 0.72 GB |
| XP-nSL, chr1 | 96 | 1 | 3.7 s / 4.7 s, 0.30 GB | 3.8 s / 4.7 s, 0.50 GB | 1.7 min / 1.7 min, 0.53 GB |
| XP-nSL, chr1 | | 8 | 0.7 s / 1.7 s, 0.33 GB | 0.8 s / 1.3 s, 0.53 GB | 15 s / 16 s, 0.72 GB |
| nSL, chr1 | 100 | 1 | 11 s / 13 s, 0.74 GB | 8.2 s / 20 s, 1.58 GB | not run |
| nSL, chr1 | | 8 | 2.2 s / 5.0 s, 0.75 GB | 1.3 s / 4.1 s, 1.59 GB | 58 s / 1.6 min, 0.57 GB |
| iHH12, chr1 | 115 | 1 | 14 s / 17 s, 0.60 GB | 12 s / 24 s, 1.68 GB | not run |
| iHH12, chr1 | | 8 | 2.6 s / 5.3 s, 0.65 GB | 1.7 s / 5.1 s, 1.69 GB | 1.5 min / 2.2 min, 0.53 GB |
| unphased iHS, chr19 | 132 | 1 | 5.2 s / 6.4 s, 0.34 GB | 4.3 s / 9.1 s, 0.63 GB | not run |
| unphased iHS, chr19 | | 8 | 1.0 s / 2.3 s, 0.34 GB | 0.7 s / 1.9 s, 0.64 GB | 39 s / 51 s, 0.20 GB |
| unphased nSL, chr19 | 100 | 1 | 4.4 s / 5.5 s, 0.35 GB | 3.5 s / 8.1 s, 0.61 GB | not run |
| unphased nSL, chr19 | | 8 | 1.0 s / 2.2 s, 0.35 GB | 0.6 s / 1.7 s, 0.62 GB | 32 s / 44 s, 0.21 GB |

**Table S5.** Import of the VCF files into tidypopgen (`gen_tibble`), once per dataset, with 1 and 8 threads: time, and peak allocated memory with 8 threads.

| Dataset | threads: 1 | threads: 8 | Memory (GB) |
| --- | --- | --- | --- |
| chr1 | 34 s | 17 s | 1.70 |
| chr10 | 22 s | 11 s | 0.99 |

| Dataset | threads: 1 | threads: 8 | Memory (GB) |
| --- | --- | --- | --- |
| chr19 | 11 s | 5.4 s | 0.51 |
| chr19_small | 1.7 s | 1.2 s | 0.19 |
| chr6 | 29 s | 13 s | 1.07 |
| scale_100k | 4.6 s | 2.1 s | 0.18 |
| scale_10k | 1.2 s | 0.9 s | 0.13 |
| scale_500k | 22 s | 7.9 s | 0.25 |
| scale_50k | 2.6 s | 1.4 s | 0.17 |
| sim_neutral | 36 s | 17 s | 1.19 |
| sim_sweep | 15 s | 5.5 s | 0.32 |
| xp_chr1 | 3.4 s | 3.1 s | 0.47 |
| xp_chr1_small | 1.3 s | 1.2 s | 0.19 |

**Table S6.** Two analyses of a whole sample from the VCF file of chromosome 19 (all 3,202 individuals), with 8 threads: iHS and nSL in each of the 26 populations, and XP-EHH between each pair of the five continental groups. Runs: the scans run (selscan: one per population or pair and statistic, each followed by `selscan norm`). Preparation: selscan's VCF file per population or group (`bcftools +split`, one thread), and tidygensel's import of the VCF file into a `gen_tibble`. Analyses: all the runs, with the standardisation of the scores. Speed-up: the total time of selscan divided by that of the program. Memory: the peak resident memory of the largest step. Fastest of two repeats.

| Workflow | Program | Runs | Preparation | Analyses | Total | Speed-up | Memory (GB) |
| --- | --- | ---: | ---: | ---: | ---: | ---: | ---: |
| iHS and nSL, each of 26 populations | selscan v3.1.0 | 52 | 5.6 min | 3.5 min | 9.2 min | 1 | 0.10 |
| iHS and nSL, each of 26 populations | gensel | 2 | none | 11 s | 11 s | 50 | 2.25 |
| iHS and nSL, each of 26 populations | tidygensel | 2 | 5.4 s | 14 s | 19 s | 29 | 7.58 |
| XP-EHH, each pair of 5 continental groups | selscan v3.1.0 | 10 | 2.9 min | 14.5 min | 17.4 min | 1 | 0.93 |
| XP-EHH, each pair of 5 continental groups | gensel | 10 | none | 33 s | 33 s | 31 | 1.78 |
| XP-EHH, each pair of 5 continental groups | tidygensel | 1 | 5.4 s | 17 s | 22 s | 47 | 4.64 |
